# TreqRate infers transcriptional kinetics from total RNA sequencing

**DOI:** 10.64898/2026.12.10.772835

**Authors:** Ioulios Konstantelos, Dimitrios J. Stravopodis, Christoforos Nikolaou

## Abstract

RNA-seq records only the net result of changes in transcription initiation, elongation, intron processing and mRNA half-life, and three per-gene observables (exonic coverage, intronic coverage and intronic slope) cannot identify four kinetic changes. We introduce TreqRate, which attributes changes in total RNA-seq coverage to these steps without metabolic labeling, reconstructing kinetics under either unchanged intron processing or unchanged half-life. Decomposing the difference between the two reconstructions cancels technical differences and identifies the dominant step at transcriptome, gene and intron level. TreqRate assigned defined perturbations (slow Pol II, splicing inhibition, nonsense-mediated decay inhibition) to the expected step. MYC’s transcriptional response mapped to initiation and weakened with MYC box II deletion. Four senescence models showed inducer-specific kinetic changes. After METTL3 inhibition, TreqRate separated a gene-wide, m^6^A-graded half-life increase from a smaller, local increase in intron residence. TreqRate links expression changes in total RNA-seq data to the kinetic steps that drive them.

## 1 Introduction

Cellular RNA abundance is the net outcome of transcriptional initiation, elongation, splicing and decay [1, 2], whose rates and contributions vary across both genes and cell states [1, 3–5]. Dedicated assays resolve individual steps: run-on and nascent-transcript sequencing map engaged RNA polymerase II [6–8], metabolic labeling supports estimates of synthesis and degradation [1, 9, 10], and reversible inhibition of elongation allows its speed to be measured [11]. These assays need time-consuming and purpose-designed experiments and cannot be applied retrospectively to existing RNA-seq libraries. Consequently, vast and heterogeneous collections of existing RNA-seq data are typically analyzed as measurements of steady-state abundance, without explicit decomposition of the kinetic processes that generated them.

Total RNA-seq after ribosomal RNA depletion captures unspliced as well as mature RNA, and therefore carries indirect kinetic information [12–14]. Within introns, read density declines from the 5^′^ to the 3^′^ end, because fewer nascent transcripts extend to distal positions [12, 15]. However, coverage alone does not reveal which kinetic step has changed: increased transcriptional input, slower elongation and slower intron processing can all raise intronic coverage [16–18], and both increased input and longer mRNA half-life can raise exonic coverage [1, 5, 10, 16]. The four kinetic changes therefore cannot all be recovered from a steady-state snapshot without further assumptions. Previous computational methods each extract part of this information: POLSTER estimates elongation rates from intronic coverage [17], SnapShot-Seq infers mRNA dynamics from a single sample [16], EISA separates transcriptional from post-transcriptional regulation [5], and INSPEcT identifies, at steady state, only the ratio of degradation to processing rates [19].

Here we introduce TreqRate, which estimates changes in initiation, elongation, intron processing and mature mRNA half-life between conditions from total RNA-seq alone, and reports which conclusions depend on which assumption (Fig. 1). For each gene, TreqRate measures the declining (blade) and flat (base) components of its intronic profiles, and its exonic density. Because three observables cannot identify four changes, it reconstructs the kinetics twice, assuming either unchanged intron processing (Anchor A), or unchanged mature mRNA half-life (Anchor B). The difference between the two reconstructions, the anchor gap, shows how strongly a conclusion depends on the assumption made. To indicate which assumption is violated, TreqRate examines how the gap changes with the heterogeneity of intron responses within genes, and whether the intronic base or exonic density carries this trend. Library capture factors are canceled algebraically where possible, rather than normalized, so that global shifts are preserved.

**Figure 1:**
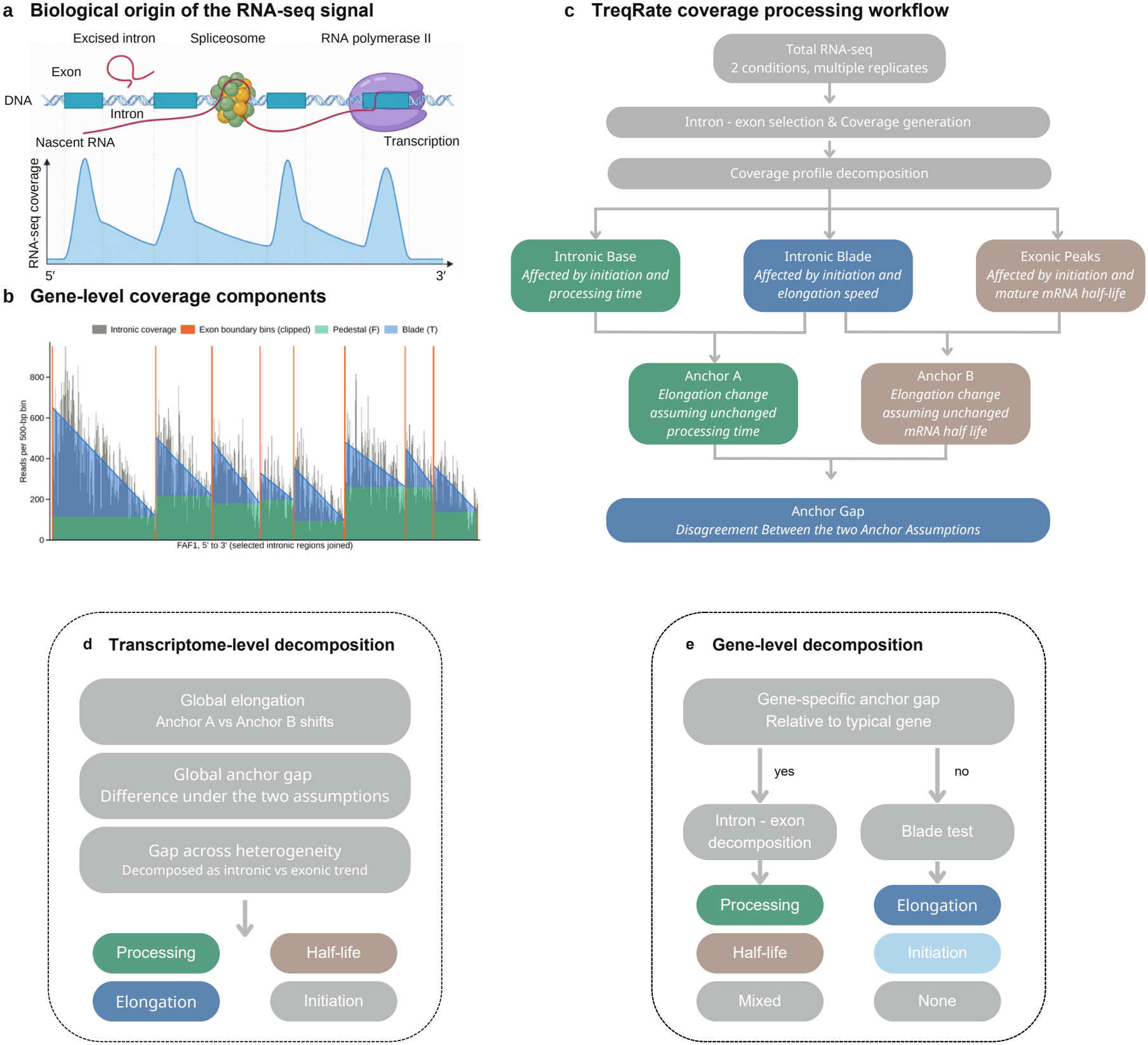
TreqRate decomposes total RNA-seq coverage into kinetic components under two alternative assumptions. a, Schematic: Origin of the total RNA-seq signal. As RNA polymerase II transcribes a gene, introns are excised co-transcriptionally by the spliceosome, so nascent RNA covers each intron with a density that declines towards its 3*^′^* end, while exons, retained in mature mRNA, show higher coverage. **b,** Coverage components in an example gene, FAF1, in a wild-type library of the R749H dataset (HEK293 cells, wild-type RNA polymerase II). Reads per 500-bp bin along the gene. The coverage profile is described by a flat intronic base (green), an intronic declining blade (blue) and high exonic coverage peaks (orange). These three observations are used by TreqRate for kinetic decomposition. **c,** TreqRate workflow. From total RNA-seq of two conditions, TreqRate separates intronic and exonic regions, generates coverage and measures three features per gene: the intronic base, which depends on transcriptional initiation and intron processing time, the intronic blade, which depends on initiation and elongation speed, and the exonic density, which depends on initiation and mature mRNA half-life. Elongation changes are reconstructed under both Anchor A (unchanged processing time) and Anchor B (unchanged mature half-life). Their difference is defined as the anchor gap. **d,** Transcriptome-level decomposition. The global elongation shift is estimated under both anchors, and the anchor gap is decomposed along within-gene intron heterogeneity, into its intronic base and exonic density components. Together, these indicate the kinetic step that most likely dominates the global change (Supplementary Table S1). **e,** Gene-level decomposition. Genes whose anchor gap departs from that of the typical gene are assigned to processing, half-life or mixed, depending on which component carries this departure. The remaining genes are assigned to elongation if the blade changes relative to both the base and the exonic density, otherwise to initiation if the base and exonic density change together, and otherwise to no change. Panel **a** was created in BioRender. Konstantelos, I. (2027) https://BioRender.com/g1xaplo

We evaluate TreqRate on three perturbations with known kinetic effects: a slow RNA polymerase II mutant, splicing inhibition and inhibition of nonsense-mediated decay. We then apply it to the transcriptional response to MYC, four models of cellular senescence and METTL3 inhibition, and show that TreqRate can distinguish different kinetic steps that produce similar changes in abundance, and states when the data cannot.

## 2 Results

### 2.1 TreqRate decomposes total RNA-seq coverage into kinetic components under two alternative assumptions

In rRNA-depleted total RNA-seq libraries, reads derive from a mixture of unspliced pre-mRNA and spliced, mature mRNA (Fig. 1a). Because most splicing is co-transcriptional [15], coverage within each intron forms a “blade” that declines from the 5^′^ to the 3^′^ end, resting on a flat base formed by transcripts whose intron has been fully transcribed but not yet removed (Fig. 1b) [12, 16]. Exons, retained in the more abundant mature mRNA, show much higher coverage. All three features scale with transcriptional initiation, and each depends on one further kinetic step: the blade on elongation speed, the base on intron processing time, and exonic density on mature mRNA half-life (Fig. 1c; Methods).

Each kinetic change therefore has its own signature. A change in initiation moves all three features together. A change in elongation moves only the blade, and shifts the elongation estimates of both anchors in the same direction. A change in processing time moves only the intronic base, and shifts only the Anchor A estimate; slower processing produces a positive anchor gap. A change in half-life moves only exonic density, and shifts only the Anchor B estimate; stabilization produces a negative anchor gap. Notably, a shift confined to one anchor can also reflect an elongation change that is masked under the other anchor by an opposite change in the quantity it assumes constant. To distinguish these explanations at the transcriptome level (Fig. 1d), TreqRate asks which component carries the gap as intron responses within genes become more heterogeneous: processing time can differ between the introns of a gene, so a trend carried by the intronic base indicates a change in processing, whereas differential stabilization of a gene’s transcripts produces a trend carried by exonic density. Genes are then assigned to a single step (Fig. 1e; Methods). Elongation changes are absolute, because library depth cancels within each gene, whereas changes in initiation, processing and half-life are relative to the typical gene.

### 2.2 TreqRate separates transcriptional elongation, mRNA processing and half-life changes in perturbations with known kinetic effects

We tested TreqRate’s decomposition of these signatures on three perturbations with a known dominant kinetic effect (Fig. 2). For each comparison, we estimated the global elongation shift under both anchors, as the difference between conditions in library-level median elongation, and compared it with pairs of libraries from the same condition (Fig. 2b, e, h). We then decomposed the anchor gap along intron heterogeneity (Fig. 2c, f, i).

**Figure 2:**
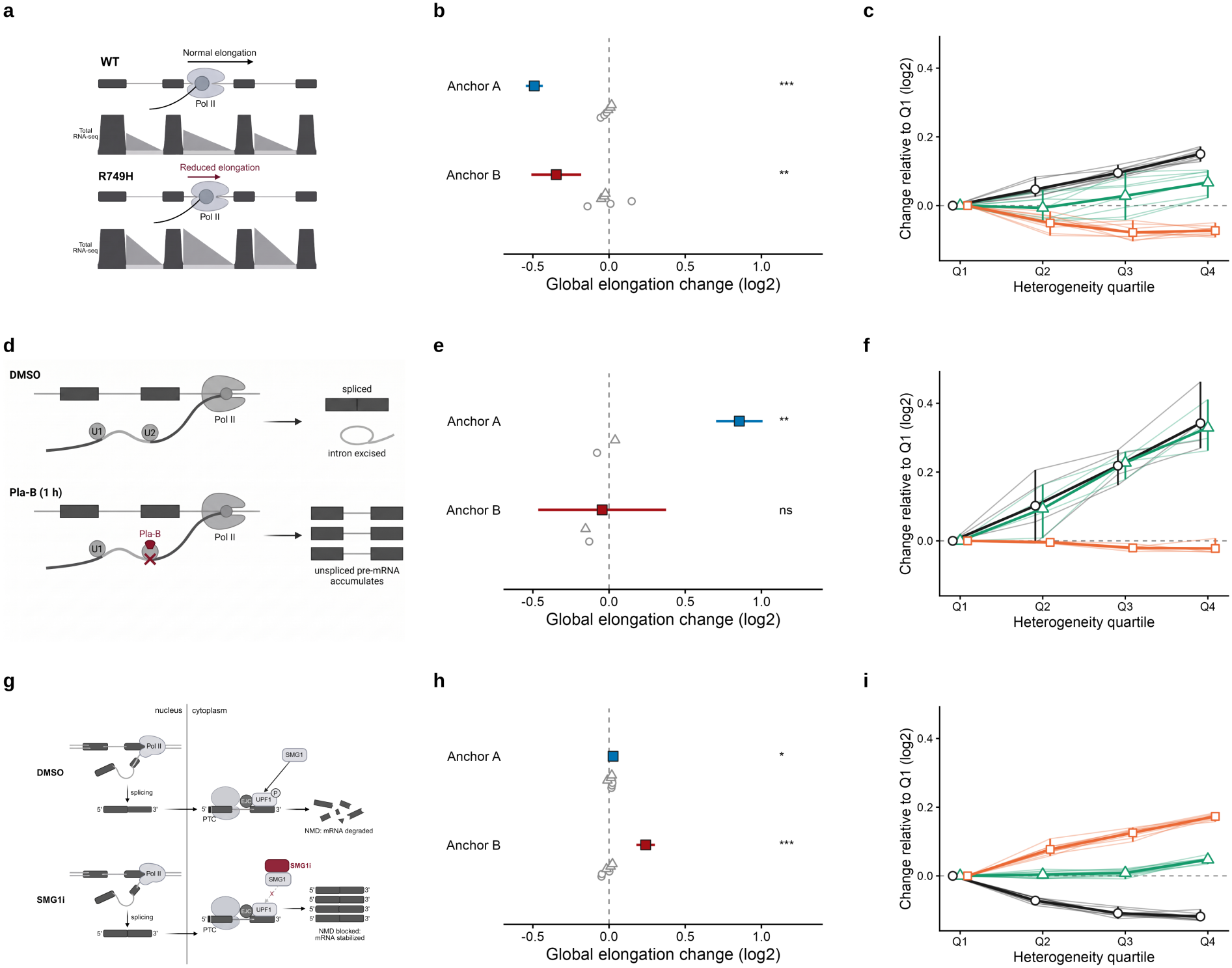
TreqRate distinguishes transcriptional elongation, mRNA processing and half-life changes in three perturbations with known kinetic effects. Rows show a slow RNA polymerase II mutant (a-c, R749H vs WT, HEK293 cells, three replicates per condition), splicing inhibition (d-f, pladienolide B vs DMSO, for 1 h, K562 cells, two replicates per condition) and NMD inhibition (g-i, SMG1i vs DMSO, for 8 h, HEK293 cells, three replicates per condition). a,d,g, Schematics of each perturbation. a, R749H slows RNA polymerase II elongation. d, Pladienolide B binds SF3B1 in the U2 snRNP and blocks branch-site recognition, so unspliced pre-mRNA accumulates. g, SMG1i blocks SMG1-mediated phosphorylation of UPF1, so transcripts carrying a premature termination codon escape decay. b,e,h, Global elongation speed change estimation under Anchor A (assumes unchanged processing time; blue) and Anchor B (assumes unchanged mature half-life; red). Filled squares, difference between the condition means of library-level median elongation; bars, 95% CI from a two-sided two-sample *t*-test on library medians. Grey open symbols, median elongation change between two libraries of the same condition (circles, control; triangles, treatment). \**P <* 0.05, \*\**P <* 0.01, \*\*\**P <* 0.001, ns, not significant. Global shifts: b, −0.49 (Anchor A) and −0.35 (Anchor B); e, +0.86 and −0.05; h, +0.03 and +0.24 log_2_ units. c,f,i, Decomposition of the anchor gap along within-gene intron heterogeneity. For each held-out cross pair, genes were ranked into quartiles by intron heterogeneity estimated from the remaining libraries (diffSplice gene-level F-statistic; in f, with two replicates per condition, the standard deviation of intron deviations in the complementary pair); anchor gap (black circles), intronic base change (green triangles) and exonic density change (orange squares) were taken from the held-out pair. Values are medians per quartile relative to the least heterogeneous quartile (Q1), so that library capture factors cancel out. Thin lines, individual held-out pairs; bold lines, mean over pairs; bars, range over pairs. Relative to the least heterogeneous quartile, the most heterogeneous quartile showed: c, gap +0.15, base +0.07, exon −0.07 (nine held-out pairs, 6510 genes); f, gap +0.34, base +0.33, exon −0.02 (four held-out pairs); i, gap −0.12, base +0.05, exon +0.17 (nine held-out pairs, 9277 genes). Panels a,b,g were created in BioRender. Konstantelos, I. (2026) (https://BioRender.com/uew768d, https://BioRender.com/7s4dphn, https://BioRender.com/cy8172k)

#### A slow RNA polymerase II mutant reduces elongation under both assumptions

We first analyzed total RNA-seq of HEK293 cells expressing wild-type RNA polymerase II or the slow R749H mutant [20]. The R749H substitution (C4 in *Drosophila* [21]) reduces elongation speed globally (Fig. 2a). TreqRate reconstructions under both anchors recovered a global slowdown (Fig. 2b): −0.49 log_2_ units under Anchor A (95% CI −0.55 to −0.43; *P* = 1.7 × 10^−5^) and −0.35 under Anchor B (95% CI −0.51 to −0.18; *P* = 0.0042), corresponding to a 29% and 21% reduction in elongation speed respectively, an effect that was not observed when comparing libraries of the same condition (Supplementary Fig. S1b). The slowdown was widespread across genes: under Anchor A, 860 of 2236 tested genes showed significantly slower elongation and 36 faster, and under Anchor B, 757 and 67 of 2245 (FDR *<* 0.05; Supplementary Fig. S1d,f). Of the 2235 genes tested under both anchors, 544 were significantly slower under both.

To ask whether processing or half-life changed together with elongation speed, we decomposed the anchor gap into its intronic and exonic components. The gap rose with heterogeneity and the trend was carried by both components: relative to genes with uniform intron responses, heterogeneous genes showed a higher intronic base (+0.07) and a lower exonic density (−0.07) (Fig. 2c). Intronic base changes differed between the introns of a gene beyond replicate noise in 3462 of 6800 genes (FDR *<* 0.05; Supplementary Fig. S1e). Since an elongation change alone produces no gap, this trend is consistent with the known coupling of elongation speed to splicing and polyadenylation-site choice [21–24]. Under this reading, both anchors support the direction of a reduction in elongation speed, the extent of which lies between the two estimates (Supplementary Table S1).

#### Splicing inhibition is identified as a change in intron processing

We next analyzed K562 cells treated for 1 h with the SF3B1 inhibitor pladienolide B (Pla-B, 1 *µ*M), which affects the U2 snRNP splicing machinery [25] (Fig. 2d). In the same system, elongation speed measured by TT-seq and mNET-seq decreased near the promoter and at the start of the first intron, but was largely unchanged across the gene body [25], the region from which TreqRate estimates elongation. As expected for a change in processing, Anchor A reported a large, spurious increase in elongation (+0.86 log_2_ units), whereas Anchor B reported no significant change (−0.05; Fig. 2e).

The anchor gap was positive in 83.5% of 3977 genes (median 0.78 log_2_ units), significantly so in 1939 genes, against 66 with a significantly negative gap (FDR *<* 0.05). The gap rose with intron heterogeneity (Fig. 2f), and the trend was carried entirely by the intronic base (+0.33 from the least to the most heterogeneous quartile), whereas exonic density did not change (−0.02). TreqRate therefore attributed the effect of splicing inhibition to longer intron residence rather than faster elongation, consistent with the broad variation in the sensitivity of individual introns to pladienolide B [26].

The response also depended on gene and intron length (Supplementary Fig. S2). The gap rose with gene length, and within genes the base rose by 0.24 to 0.26 log_2_ units per doubling of intron length, against at most 0.02 between libraries of the same condition. Introns of the same gene nevertheless responded more alike than random introns, consistent with coordinated splicing within genes [27, 28].

To assess whether TreqRate captures intron-specific processing changes, we compared changes in the intronic base with the loss of splicing completion measured independently by TT-seq following Pla-B treatment. The two measurements were positively correlated across 2989 matched introns (Spearman *ρ* = 0.55, 95% CI 0.52 to 0.58; Supplementary Fig. S2e; Supplementary Note 6). This association persisted after centring each measurement within genes (*ρ* = 0.44, 95% CI 0.40 to 0.48; 2518 introns from 822 genes; Supplementary Fig. S2f), supporting the ability of TreqRate to resolve intron-specific processing responses beyond shared gene-level changes.

#### NMD inhibition is identified as a change in mature-mRNA half-life

We next analyzed HEK293 cells treated for 8 h with the SMG1 kinase inhibitor SMG1i, which prolongs the half-life of NMD-sensitive mRNAs (Fig. 2g), using the rRNA-depleted libraries of a TimeLapse-seq study [29] as conventional total RNA-seq, without their nucleotide conversions. NMD inhibition prolongs the half-life of NMD-sensitive transcripts without directly affecting elongation or intron processing [29, 30]. As expected, the shift was largely confined to Anchor B (+0.24 log_2_ units, *P* = 3.9 × 10^−4^), with Anchor A reporting a much smaller change (+0.03, *P* = 0.036; Fig. 2h).

Because the gap of each gene also contains the change in relative capture of exonic and intronic RNA (*κ*), we read it along intron heterogeneity, where *κ* cancels. The gap fell with heterogeneity, opposite to the trend under splicing inhibition (Fig. 2i). The trend was carried by exonic density (+0.17 from the least to the most heterogeneous quartile), whereas the intronic base rose only slightly (+0.05). This is the pattern expected when only some isoforms of a gene are stabilized, because the introns they contain, such as retained introns, then change differently from the other introns of the gene.

The same cells were labeled with 4-thiouridine during the last 2 h of treatment, so the same libraries also provide per-gene changes in synthesis and degradation, estimated independently by EZbakR from nucleotide conversions [29]. These supported the assignment at the gene level (Supplementary Fig. S3a-f). The anchor gap followed the measured change in stability (Spearman *ρ* = −0.63; 95% CI −0.65 to −0.62; *n* = 7865) more closely than exonic density alone did (|*ρ*| = 0.57), whereas the intronic base did not follow it (*ρ* = −0.03). Relative initiation under Anchor A followed measured synthesis (*ρ* = 0.41; 95% CI 0.39 to 0.43; *n* = 7885). The gap was also more negative in genes that express a larger share of isoforms containing a premature termination codon; in the highest class, exonic density rose by 0.40 relative to genes without such isoforms, whereas the intronic base changed by no more than 0.04 in any class.

Across the three perturbations, the two TreqRate reconstructions and the decomposition of their disagreement thus distinguished the altered kinetic step: a shift in the same direction under both anchors for the slower polymerase, a shift confined to Anchor A and carried by the intronic base for splicing inhibition, and a shift largely confined to Anchor B and carried by exonic density for NMD inhibition.

### 2.3 TreqRate improves the discrimination of kinetic perturbations relative to exon–intron split analysis

We next compared TreqRate with exon-intron split analysis (EISA) [5], a widely used method that separates transcriptional from post-transcriptional regulation based on changes in intronic and exonic read counts (Supplementary Note 7). The methods differ in two ways. First, TreqRate separates intronic coverage into the blade and the base, which depend on different kinetic steps. Second, EISA normalizes intronic and exonic counts separately to their library totals. This removes changes shared by most genes [31], which can be the main kinetic difference between two conditions. TreqRate is instead formulated so that its elongation and gap estimates are ratios between features of the same gene and library. Library depth cancels in these ratios without normalization, so global shifts are retained.

We first compared the global changes that each method reported in the three perturbations (Fig. 3a). In the R749H mutant, EISA reported an increase in intronic abundance (+0.20 log_2_ units) with unchanged exonic abundance (−0.01), which cannot distinguish increased transcription from nascent RNA accumulating behind a slower polymerase. As shown above, TreqRate reported slower elongation under both anchors, without a significant anchor gap (−0.12). After Pla-B treatment, EISA reported a decrease in intron abundance (−0.17), which reads as reduced transcription and does not reveal the longer intron residence, whereas TreqRate reported a positive gap (+0.75) carried by the intronic base. After SMG1i treatment, EISA reported only a small exonic increase (+0.03), whereas TreqRate reported a negative gap (−0.21) carried by exonic density.

**Figure 3:**
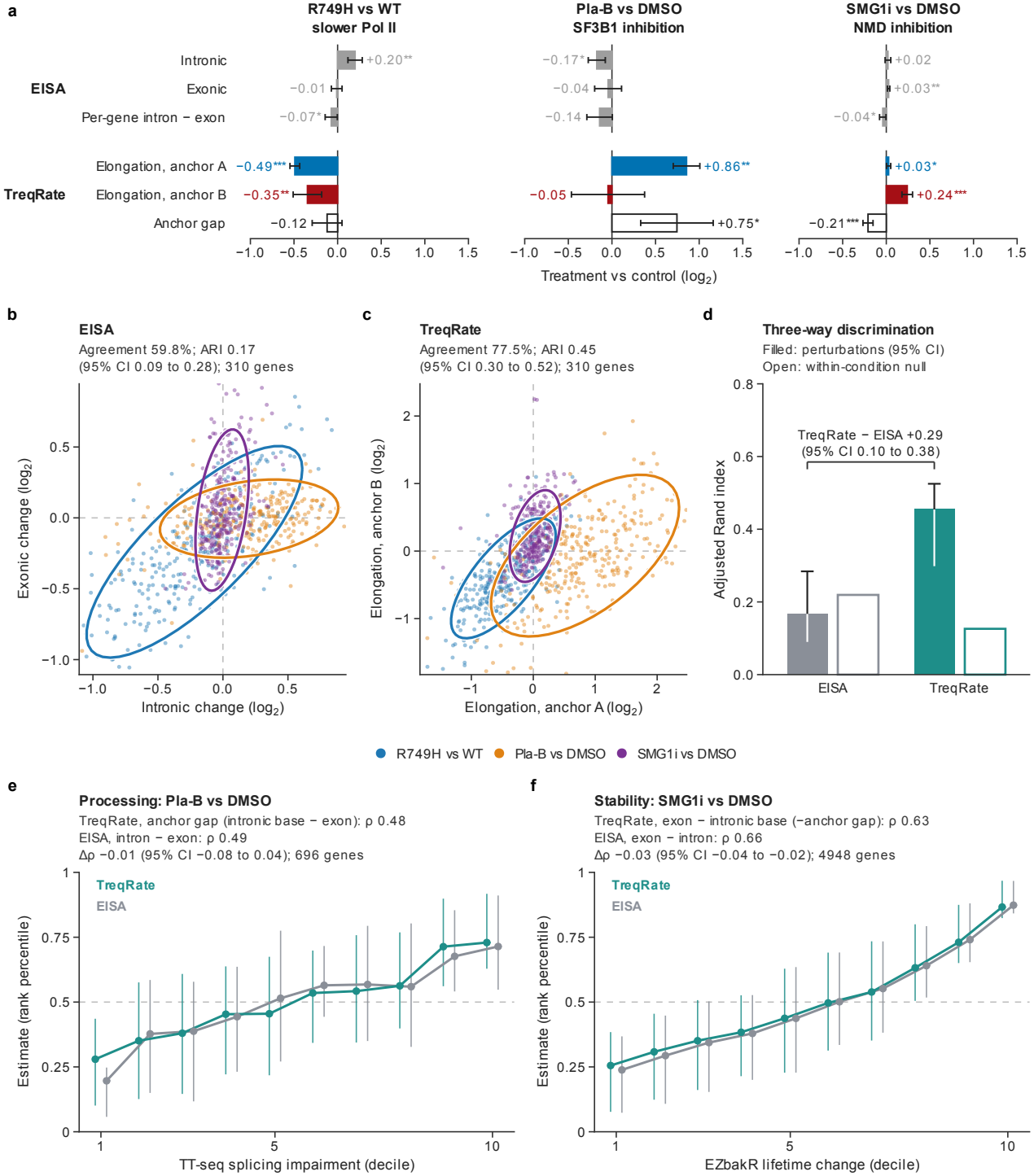
TreqRate retains the shared kinetic response that EISA normalization removes, and provides a deeper kinetic decomposition, at comparable accuracy in ranking genes. Same libraries as Fig. 2 (R749H vs WT, HEK293 cells; Pla-B vs DMSO, 1 h, K562 cells; SMG1i vs DMSO, 8 h, HEK293 cells), analyzed by EISA [5] and TreqRate. a, Transcriptome-wide changes. EISA (grey): difference between conditions of library medians of normalized log_2_ intronic and exonic levels, and of each gene’s intron-minus-exon difference; intronic and exonic counts are normalized separately to their library totals. TreqRate: global elongation change under the two alternative assumptions, Anchor A (blue) and Anchor B (red), as in Fig. 2b, e, h, and the anchor gap (black). Bars, 95% CI from a two-sided two-sample *t*-test on library-level values; \**P <* 0.05, \*\**P <* 0.01, \*\*\**P <* 0.001. b,c, Genes of the three perturbations in EISA’s (b; intronic and exonic change) and TreqRate’s (c; elongation changes under Anchor A and Anchor B) estimate space, for 310 genes measured by both methods in all three experiments; per-gene values are means over cross-condition pairs. Ellipses, region expected to contain 90% of the genes of each perturbation (multivariate *t* fit). d, Evaluation of assignment of genes to their perturbation by a three-component Gaussian mixture (full covariance, standardized features) fitted to the estimates in b and c: adjusted Rand index (ARI) with 95% paired bootstrap CI (2000 resamples); filled bars, and the same procedure applied to a within-condition pair per experiment (open bars). e,f, Ranking of genes against independent measurements: loss of splicing completion measured by TT-seq under Pla-B (e; TreqRate anchor gap, EISA intron-minus-exon change; 696 genes) and stability change estimated by EZbakR under SMG1i (f; TreqRate exon minus intronic base, that is −anchor gap; EISA exon-minus-intron change; 4948 genes). Genes were binned into deciles of the measurement value; mean rank percentile of each method’s estimate per decile, so that an estimate unrelated to the measurement lies at 0.5 (dashed line). *ρ*, Spearman correlation; Δ*ρ*, difference between methods with 95% paired bootstrap CI over genes (2000 resamples).

EISA’s removal of global shifts also affects gene-level kinetic information. Normalizing each compartment to its library total shifts the change of every gene by the same constant, so that each gene’s change is reported only relative to the shared response, which is discarded. We thus asked whether the gene-level estimates of each method could assign genes to their perturbation. On 310 genes measured in all three experiments, a three-component Gaussian mixture fitted to TreqRate’s elongation estimates under both anchors assigned 77.5% of genes to their perturbation (adjusted Rand index, ARI, 0.45; 95% CI 0.30 to 0.52), against 59.8% for EISA’s intronic and exonic changes (ARI 0.17; 0.09 to 0.28; Fig. 3b-d). Only TreqRate exceeded the separation found between pairs of libraries from the same condition (ARI 0.13 for TreqRate and 0.22 for EISA). This difference reflects the shared response: the EISA clouds had a compressed common center, whereas the TreqRate clouds were displaced by the global shift of each perturbation (Fig. 3b-d).

Because a shared shift leaves gene ranks unchanged, and elongation changed little in these two perturbations, both methods ranked genes similarly against external measurements: loss of splicing completion measured by TT-seq under Pla-B (*ρ* = 0.48 for the anchor gap and 0.49 for EISA; difference −0.01, 95% CI −0.08 to 0.04; 696 genes; Fig. 3e), and stability change under SMG1i (*ρ* = 0.63 and 0.66; difference −0.03, 95% CI −0.04 to −0.02; 4948 genes; Fig. 3f). TreqRate thus resolves four kinetic steps under explicit assumptions, where EISA distinguishes two, and retains the global kinetic response, with gene-ranking accuracy within 0.03 of EISA’s.

### 2.4 TreqRate identifies an increase in transcriptional initiation under MYC activity, enriched in MYC-dependent targets

MYC binds the promoter-proximal regions of most actively transcribed genes, and has been proposed to act mainly through pause release [32] or polymerase loading [33], but it has also been linked to elongation [33–35] and splicing [36, 37], so which step dominates at steady state remains open. We applied TreqRate to total RNA-seq from SH-EP/TET21/N neuroblastoma cells expressing an empty vector (EV), wild-type MYC, or MYC lacking MYC box 0 (ΔMB0) or MYC box II (ΔMBII) [38]. Because MYC was reported to raise total nascent RNA [38] and no spike-ins were used, initiation is reported relative to the typical gene; polymerase loading and pause release both enter the model as transcriptional input and cannot be distinguished.

For wild-type MYC against EV, TreqRate did not resolve a change in gene-body elongation, either globally (Anchor A −0.04 log_2_ units, *P* = 0.57; Anchor B −0.09, *P* = 0.48; Fig. 4b) or for any single gene (FDR *<* 0.05), although a between-library dispersion of 0.2 to 0.3 log_2_ units means that a moderate change cannot be excluded. Processing and half-life likewise showed no detectable change: only 2 of 4684 genes had a significant anchor gap and 2 of 2144 had significant intron heterogeneity. Along heterogeneity, the intronic base and exonic density varied together, and the gap showed no trend (Fig. 4c). TreqRate attributes this co-scaling of the two components, without an anchor gap or a significant change in elongation, to differences in transcriptional initiation.

**Figure 4:**
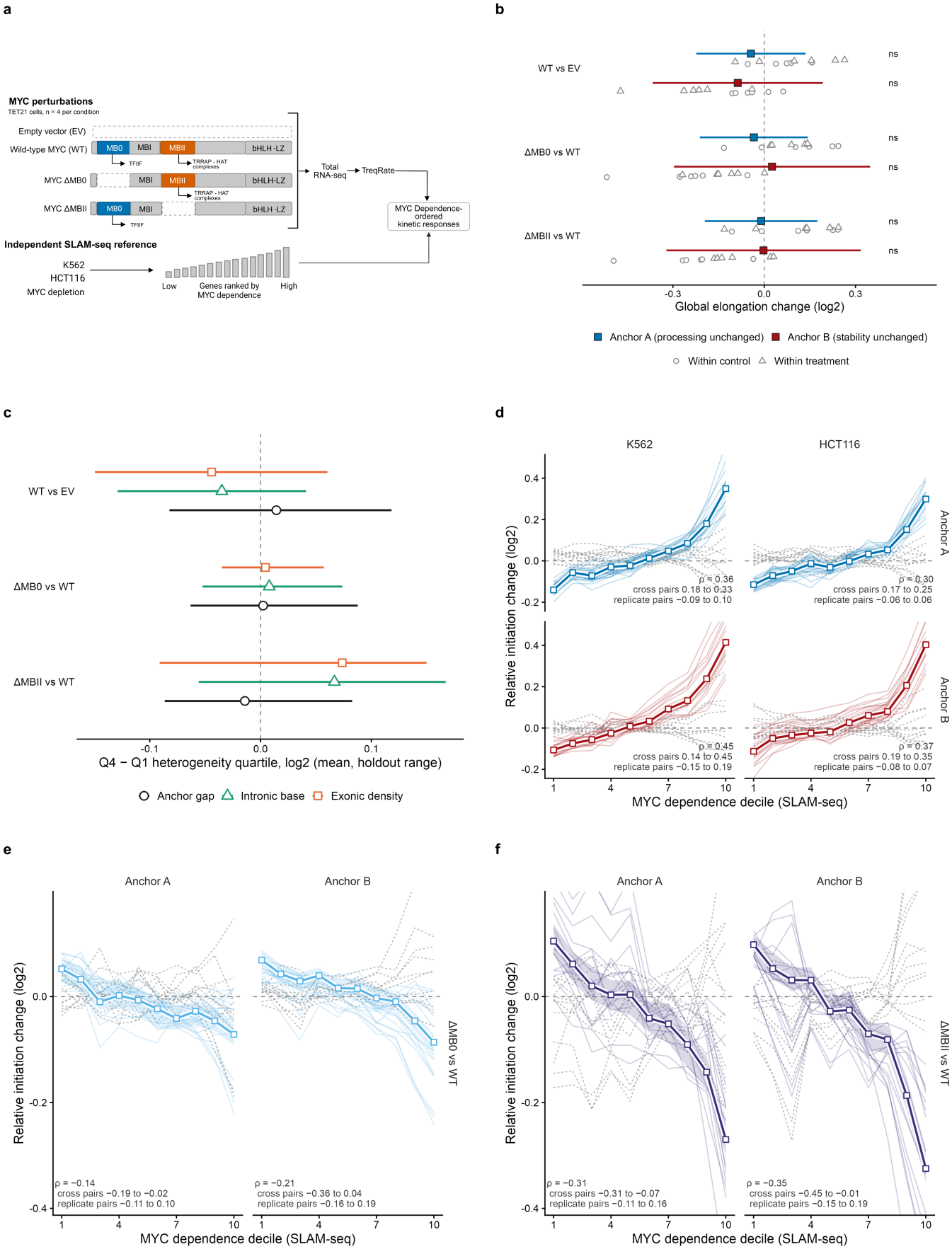
TreqRate assigns the transcriptional response to MYC to initiation, ordered by independently measured MYC dependence. a, Experimental design. SH-EP/TET21/N neuroblastoma cells expressing an empty vector (EV), wild-type MYC (WT), or MYC lacking MYC box 0 (ΔMB0) or MYC box II (ΔMBII), four replicates per condition [38]. Genes were ranked by an independent measure of MYC dependence: the loss of newly synthesized RNA after auxin-induced degradation of endogenous MYC, measured by SLAM-seq in K562 and HCT116 cells [39]. **b,** Global elongation speed change estimates under Anchor A (blue) and Anchor B (red) for wild-type MYC versus empty vector, ΔMB0 and ΔMBII. Filled squares, difference between the condition means of library-level median elongation change; bars, 95% CI from a two-sided two-sample *t*-test on library medians; grey open symbols, pairs of libraries from the same condition (circles, control; triangles, treatment). **c,** Decomposition of the anchor gap along within-gene intron heterogeneity for the three contrasts, computed as in Fig. 2c: difference between the most and least heterogeneous quartiles (Q4 − Q1) of the anchor gap (black circles), intronic base change (green triangles), and exonic density change (orange squares); points, mean over the 16 held-out library pairs; bars, range over pairs. **d,** Relative initiation change (centered on reference genes) for WT vs EV per decile of MYC dependence, under Anchor A (top) and Anchor B (bottom), for the K562 (left) and HCT116 (right) rankings. Bold line, median per decile of the limma estimate, with shaded 95% bootstrap interval over genes; thin colored lines, each of the 16 EV-WT library pairs; dashed grey lines, each of the 12 pairs of libraries from the same condition. *ρ*, partial Spearman correlation between initiation change and MYC dependence, given expression level, for the limma estimate, with its range over cross and replicate pairs. The *y*-axes are scaled to the limma estimate; single library pairs may extend beyond the panel. **e,f**, As **d** for ΔMB0 vs WT (**e**) and ΔMBII vs WT (**f**), K562 ranking, with Anchor A (left) and Anchor B (right); **e** and **f** share one *y*-axis. Library-level scores and Welch tests for both rankings are shown in Supplementary Fig. S4. Panel **a** was created in BioRender. Konstantelos, I. (2026) https://BioRender.com/h7z16e7

To examine this assignment with independent data, we ranked genes by their MYC dependence, defined as the loss of newly synthesized RNA after acute MYC degradation, measured by SLAM-seq in K562 and HCT116 cells [39] (Supplementary Note 8). Relative initiation rose steadily with MYC dependence under both anchors (Fig. 4d), with a partial Spearman correlation, given expression level, of *ρ* = 0.36 (*n* = 3531) under Anchor A and *ρ* = 0.45 (*n* = 6601) under Anchor B for the K562 ranking (0.30 and 0.37, respectively, for HCT116). The intronic base and exonic density thus rose together, as expected for a change in initiation. A library-level score, computed from exonic density, was also higher for wild-type MYC than for EV (+0.58; 95% CI 0.38 to 0.78; Welch *P* = 0.0009; Supplementary Fig. S4).

Relative to wild-type MYC, neither MYC box deletion resolvably changed elongation (shifts of at most 0.03), and no gene showed a significant gap or significant intron heterogeneity. Deletion of MBII, which recruits TRRAP-containing histone-acetyltransferase complexes [38], reduced the initiation response at MYC-dependent genes (Fig. 4f; library-level score −0.41, *P* = 0.011). Deletion of MB0 shifted it in the same direction, but not significantly (−0.10, *P* = 0.25; Fig. 4e). Thus, TreqRate placed both the response to wild-type MYC and its reduction by loss of MBII into changes of transcriptional initiation.

### 2.5 Transcriptional kinetics of different senescence models largely vary at both the transcriptome-wide and single-gene levels

Cellular senescence is a stable proliferative arrest triggered by diverse inducers, with highly heterogeneous phenotypes [40]; across eight senescence models, only 50 RNAs increased and 18 decreased [41]. We applied TreqRate to four of these models: replicative senescence of IMR-90 cells, doxorubicin- and oncogene (HRAS)-induced senescence of WI-38 fibroblasts, and irradiation-induced senescence of HUVECs. The exonic change reproduced the published differential expression in every model (Spearman *ρ* = 0.973 to 0.980). Because senescent cells are enlarged [40], global Anchor B shifts may partly reflect a change in capture, and three models have only two libraries per condition.

The models differed in their global estimates (Fig. 5a) and in the decomposition of their anchor gap (Fig. 5b). In oncogene-induced senescence, the shift was confined to Anchor B (+1.07 log_2_ units, *P* = 0.011; Anchor A −0.05, *P* = 0.57), and exonic density carried the gap trend, which points to a global change in mature mRNA half-life. In irradiated HUVECs, the anchors shifted slightly in opposite directions (Anchor A +0.07, *P* = 0.008; Anchor B −0.08, *P* = 0.035), and the intronic base and exonic density rose in parallel along heterogeneity, compatible with changes in initiation. Upon doxorubicin treatment, both anchors shifted upwards (Anchor A +0.15, *P* = 0.12; Anchor B +0.22, *P* = 0.057) and every senescent-control pair exceeded both within-condition pairs, which suggests a mild increase in elongation that two libraries per condition cannot strongly establish. In replicative senescence, the shift was confined to Anchor B (+0.30, *P* = 0.035; Anchor A +0.03, *P* = 0.28), but exonic density did not carry the gap trend, so the dominant step was not identifiable: the shift is consistent with a change in half-life shared by all genes, or with faster elongation masked under Anchor A by shorter intron residence.

**Figure 5:**
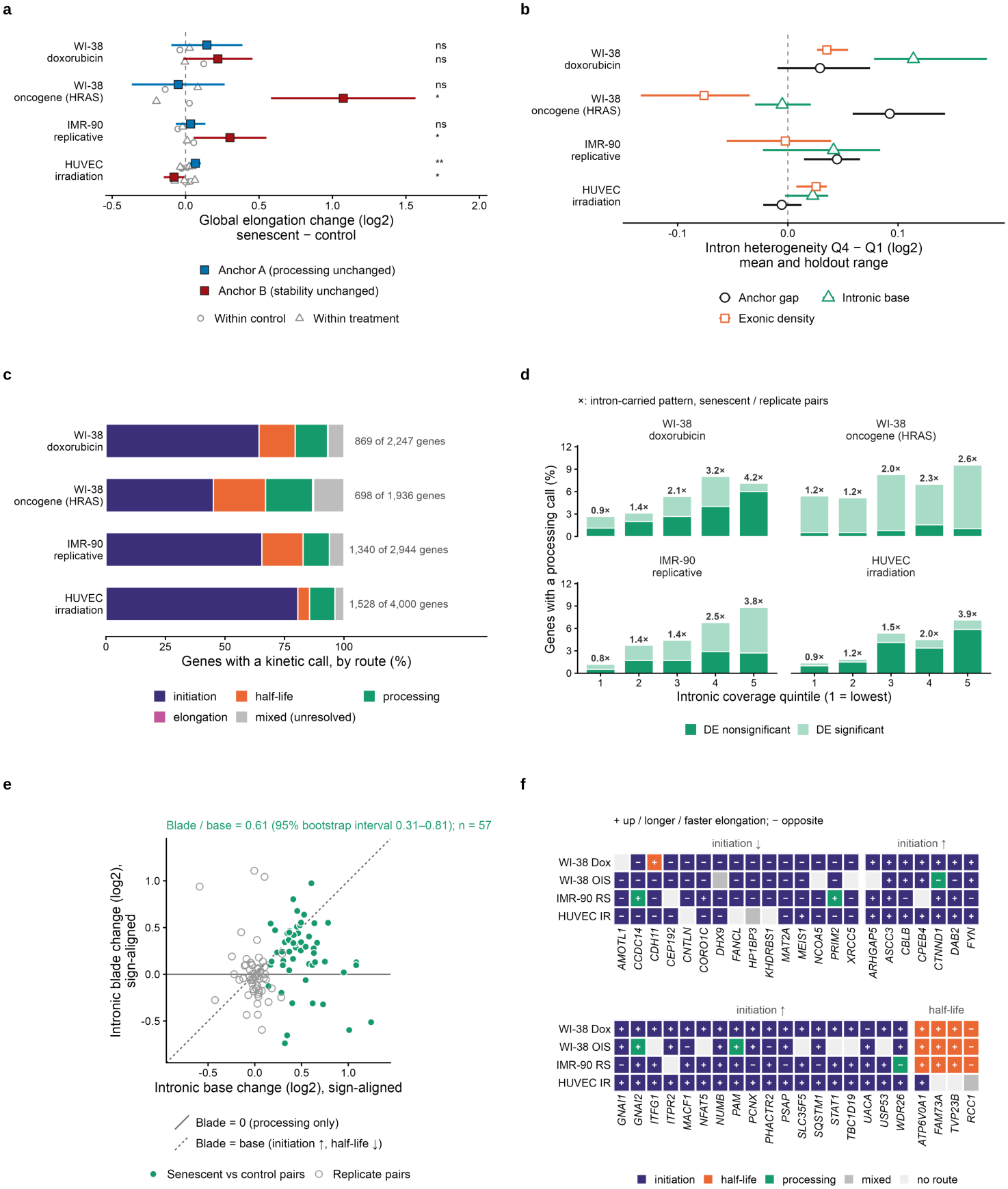
Senescence models differ in their kinetic changes at the transcriptome and gene level. Four senescence models from Casella et al. [41]: doxorubicin- and oncogene (HRAS)-induced senescence of WI-38 cells, replicative senescence of IMR-90 cells and irradiation-induced senescence of HUVECs (two libraries per condition, three for HUVECs). **a,** Global elongation change, senescent versus control, under Anchor A (blue) and Anchor B (red), as in Fig. 2b; bars, 95% CI from a two-sided two-sample *t*-test of library medians; grey open symbols, within-condition library pairs (nulls). *^∗^P <* 0.05, *^∗∗^P <* 0.01; ns, not significant. **b,** Decomposition of the anchor gap along within-gene intron heterogeneity: most minus least heterogeneous quartile (Q4 − Q1) of the anchor gap (black circles), intronic base (green triangles) and exonic density (orange squares); points, mean over held-out library pairs; bars, range over pairs. **c,** Kinetic step assigned per gene (FDR *<* 0.15), as a percentage of genes with a TreqRate-assigned kinetic call; number, called genes / genes in the gene-level set (base estimated on at least two gated introns and an exonic level). Mixed, gene-specific gap carried by both components (non-identifiable). **d,** Genes with a processing call per intronic coverage quintile, separated into genes unchanged (dark) or changed (light) in the differential expression analysis of Casella et al. with the same FDR threshold. Number above bars, frequency of large intron-carried patterns (gene-specific anchor gap *>* 0.5 log_2_, at least two-thirds carried by the intronic base) in senescence-control library pairs relative to within-condition library pairs. **e,** Intronic blade change against intron base change for processing calls on differential expression unchanged genes in the top two coverage quintiles (green, senescent vs control pairs; grey open circles, replicate pairs), aligned to the sign of the base change in senescent-control pairs. Solid line, blade unchanged (most plausible change in processing); dashed line, blade equal to base (most plausible canceling of initiation and half-life changes). Ratio of medians with 95% percentile bootstrap interval over gene-model observations (2000 resamples). **f**, Genes in the gene-level set of all four models whose direction label is shared by at least three models (44 of 1444 genes), grouped by their shared kinetic label. Tile colour, step called in each model; +/− direction; light grey, no call.

We then assigned each gene to at most one kinetic step per model (Methods), using the false discovery rate of the published analysis (0.15) and genes with an intronic base measured on at least two introns (1936 to 4000 genes per model). To define the limits of these calls, we compared how often each pattern arose between senescent and control libraries and between libraries of the same condition (Supplementary Fig. S5b). Large initiation-type and half-life-type patterns were at least 5-fold more frequent between conditions, whereas large processing-type patterns were only 1.2- to 1.6-fold and large elongation changes 1.1- to 1.3-fold more frequent. Initiation and half-life calls were therefore well separated from replicate noise, elongation was not detectable for individual genes at this depth, and processing calls depended on intronic coverage as shown below.

Kinetic calls were made for 698 to 1528 genes per model (Fig. 5c). Initiation was the most frequent step in every model, from 45% of called genes in oncogene-induced senescence to 81% in irradiated HUVECs. Half-life calls were most frequent in oncogene-induced senescence (22%) and rarest in HUVECs (5%), indicating alignment of the gene-level responses to the global decomposition. Processing calls became more reliable with intronic coverage (Fig. 5d; Supplementary Fig. S5a).

Intron-carried patterns were no more frequent than replicate noise in the lowest coverage quintile (ratio 0.75 to 1.18), but 2.6- to 4.2-fold more frequent in the highest. In this quintile, 1.0% to 6.0% of genes had a processing call without a significant change in expression, which differential expression analysis cannot detect. Some of these calls may also reflect an initiation change offset by an opposite change in half-life. The blade, which follows initiation but not processing, moved by 0.61 times the base in well-covered processing calls without a net expression change, against 0.92 in initiation calls, suggesting a mixture of true processing changes and initiation changes canceled by half-life (Fig. 5e; Supplementary Fig. S5c; Supplementary Note 9).

Few genes changed through the same step across models. Of 1444 genes in the gene-level set of all four models, 44 had the same step and direction in at least three (Fig. 5f): 40 in initiation, four in half-life and none in processing. The same expression change could also arise through different steps in different models. The heterogeneity of senescence thus extends from expression to the underlying kinetic steps, and a shared expression signature need not reflect a shared regulatory mechanism.

### 2.6 METTL3 inhibition increases mRNA half-life gene-wide and intron residence locally

N^6^-methyladenosine (m^6^A), deposited co-transcriptionally by METTL3, is the most abundant internal mRNA modification, and has been linked to both mRNA decay [42] and splicing kinetics [43]. To ask how the effects of m^6^A loss are distributed between these steps, we applied TreqRate to six cancer lines treated with the METTL3 inhibitor STM3675 (1 *µ*M, 24 h) or DMSO, with GLORI m^6^A maps of the same lines in DMSO [44]. Inhibitor maps existed only for CAOV3, in which STM3675 removed a median of 80% of m^6^A, and the number of methylated sites in DMSO closely tracked m^6^A loss per gene (Spearman *ρ* = 0.95). We therefore used the DMSO map of each line as a proxy for m^6^A loss, which assumes comparable removal in the other five lines.

The global estimates of the two anchors diverged in every line (Fig. 6a). Anchor A reported no change or a slight decrease (−0.17 to −0.01; *P <* 0.05 in two lines, OE21 and SKOV3), and Anchor B an increase (+0.04 to +0.34; *P <* 0.05 in four lines, CAOV3, A549, EFO21 and OE21), with a negative anchor gap in all six lines (−0.15 to −0.47). This does not indicate a global change in elongation, which would shift both anchors in the same direction. Along intron heterogeneity, the gap became more negative in every line (−0.01 to −0.07), carried more by exonic density (+0.03 to +0.15) than by the intronic base (−0.01 to +0.10; Fig. 6b). This points to longer mature mRNA half-life, although the pattern exhibits heterogeneity between different lines, with both components rising in COV644 and EFO21.

**Figure 6:**
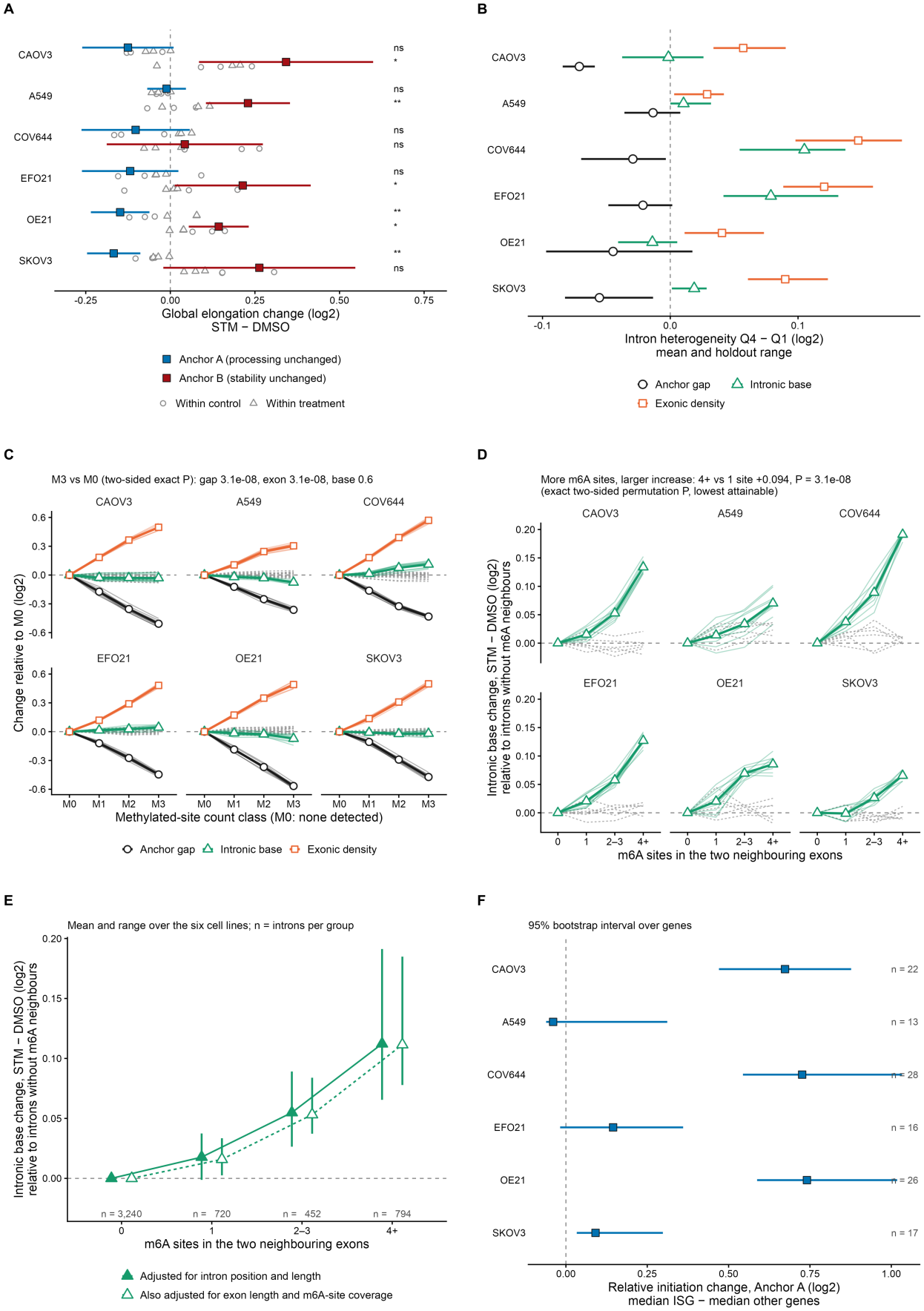
METTL3 inhibition produces a half-life change graded with m^6^A content and a local increase in intron residence next to methylated exons. Six cancer cell lines were treated with STM3675 (1 *µ*M, 24 h) or DMSO, three replicates each; m^6^A from GLORI maps of each line in DMSO [44]. a, Global elongation change, STM3675 minus DMSO, under Anchor A (blue) and Anchor B (red), as in Fig. 2b. b, Decomposition of the anchor gap along intron heterogeneity (Q4 − Q1), as in Fig. 4c; mean and range over the nine held-out library pairs. c, Change in anchor gap (black circles), intronic base (green triangles) and exonic density (orange squares) per m^6^A class relative to genes without a detected methylated site (M0); M1-M3, tertiles of the number of methylated sites (covered by at least 20 GLORI reads, with at least 25% of reads methylated, as in the deposited site table) among genes with at least five covered sites. Bold lines, mean STM3675 minus mean DMSO of the library class scores; thin colored lines, each of the nine cross-library pairs; dashed grey lines, each of the six within-condition pairs. *P*, exact two-sided permutation test over all 20^6^ joint assignments of treatment labels within lines. d, Change in the intronic base of introns by number of methylated sites in the two flanking exons, relative to introns of the same gene whose flanking exons are covered but unmethylated (0), per line; per-library regression is adjusted for relative intron position, intron length and last intron. Lines as in c. *P* for the gradient as in c; 3.1 × 10*^−^*^8^ is the smallest attainable value. e, As d, mean and range over the six lines, for the main comparison (filled) and with flanking-exon length and the number of GLORI-covered sites added (open); *n*, introns per group (median number over lines). f, Relative initiation change under Anchor A in interferon-stimulated genes (MSigDB Hallmark interferon-*α* response) minus other genes; median difference with 95% bootstrap interval over genes (2000 resamples); *n*, ISGs tested.

Because the regulator, m^6^A content, was measured in these lines, we also decomposed the gap along m^6^A content, which cancels any capture offset in the same way. We compared genes without a detected methylated site (M0) with tertiles of increasing site number (M1-M3; Fig. 6c). The gap became more negative with m^6^A content in every line (M3 relative to M0, −0.36 to −0.57). This was carried by exonic density (+0.30 to +0.57), whereas the intronic base did not change consistently (−0.08 to +0.11). Over the full panel, the difference between M3 and M0 was −0.46 for the gap and +0.47 for exonic density (both *P* = 3.1 × 10^−8^), but −0.01 for the intronic base (*P* = 0.60). This effect is consistent with the stabilization of m^6^A-containing mRNAs in METTL3-knockout cells [42]. The gene-level base averages all introns of a gene, and could therefore miss a processing change confined to a smaller subgroup of them. We compared introns flanked by a methylated exon with the rest of the introns of the same gene, which share its initiation and half-life. After METTL3 inhibition, the base of flanked introns rose by 0.058 log_2_ units relative to unflanked ones (*P* = 3.1 × 10^−8^; positive in all six lines). The increase grew with the number of methylated sites in the flanking exons, from +0.02 for one site to +0.11 for four or more (Fig. 6d), and this gradient was unchanged after accounting for exon length and the number of covered sites (Fig. 6e). Loss of m^6^A therefore increased the residence of introns next to methylated exons, consistent with the slower splicing of such introns after METTL3 depletion [43] and with the intron retention reported downstream of long, m^6^A-rich exons [44].

METTL3 inhibition also induces an interferon response in these cells [44]. Relative initiation of interferon-stimulated genes rose in CAOV3, COV644 and OE21 (+0.68 to +0.74), weakly in EFO21 and SKOV3 (+0.14 and +0.09) and not in A549 (−0.04; Fig. 6f), without a half-life shift relative to genes of the same m^6^A class. TreqRate thus separated three responses in the same libraries: a gene-wide increase in half-life graded with m^6^A content, a smaller, local increase in intron residence next to methylated exons, both present in all six lines, and increased initiation of interferon-stimulated genes, which varied between lines.

## 3 Discussion

TreqRate decomposes changes in total RNA-seq coverage into changes in initiation, elongation, intron processing and mature-RNA half-life, without metabolic labeling, spike-ins or additional assays. It does so by using three observables per gene: the intronic blade, the intronic base, and exonic density. As three observables cannot identify four kinetic changes, TreqRate does not force a single reconstruction. It reports two, assuming either unchanged intron processing (Anchor A) or unchanged mRNA half-life (Anchor B), and uses their difference, the anchor gap, to measure how strongly each conclusion depends on its assumption.

TreqRate treats the non-identifiability of the kinetic system as information rather than an obstacle. A global elongation estimate is interpretable only when both anchors agree, as after R749H. Where they diverge, TreqRate resolves their difference from comparisons that cancel exonic-to-intronic capture: how the gap and its components vary with within-gene intron heterogeneity, or along a known regulator such as *m*^6^A content. This logic placed splicing inhibition in processing and NMD inhibition in half-life, although in both cases one anchor alone reported a large, spurious elongation change. Conversely, in cases such as replicative senescence, where the anchors and the decomposition did not converge, TreqRate reported the change as not identifiable at the transcriptome level, rather than forcing an interpretation.

Compared with EISA, TreqRate resolves four kinetic steps rather than two and retains the global response that separate normalization removes, which improved the assignment of genes to their perturbation (adjusted Rand index 0.45 versus 0.17), at similar gene-ranking accuracy.

Where independent kinetic measurements were available, TreqRate’s assignments agreed with them at the level of individual genes. Under NMD inhibition, the anchor gap tracked metabolically labeled changes in mRNA stability. In MYC-expressing cells, relative initiation rose with an independently measured MYC dependence obtained in other cell types, and deletion of the MBII domain reduced this response beyond the variation between libraries. TreqRate was able to further provide intron-level processing effects, identifying intron responses that depended on gene and intron length under splicing inhibition, and detecting local intron processing changes in METTL3 inhibition. Applied to systems without such measurements, TreqRate resolved kinetic structure at two levels.

In senescence, different inducers were accompanied by different global dominant steps. While most gene-level expression changes were assigned to initiation, TreqRate predicted that the same expression change could arise through different underlying mechanisms in different models of senescence. Upon METTL3 inhibition, TreqRate separated a gene-wide half-life change graded with m^6^A content from a local increase in residence of introns adjacent to methylated exons. These two observations reconcile views of m^6^A that are often presented as alternatives: m^6^A is not required for most splicing but determines mRNA turnover [42], and m^6^A near splice junctions accelerates splicing [43]. Both can hold, at different scales and in different parts of the transcript, and a method that separates the two in one measurement is needed to see this.

Several limitations follow from the model and the data. First, the intronic observables are less precise than exonic density, per-gene elongation calls were the rarest, and processing calls were only modestly enriched over replicate noise, so a complete gene-level decomposition needs deep, high-quality libraries. This limitation is shared by all methods aiming to capture elongation speed from steady-state RNA signals. Second, without spike-ins, global Anchor B shifts may contain a change in relative exonic and intronic capture, particularly where cell size and RNA content change, as in senescence; only comparisons between gene groups are free of this offset. Third, the kinetic steps are defined by the model: mature half-life refers to everything that follows intron removal, including export and nuclear decay of mature RNA, and intron processing everything from the completion of the transcription of the intron, until it is non-recoverable in sequencing. Fourth, intron selection favors long, well-covered introns, so conclusions apply to the genes TreqRate can measure which may differ from short genes most affected by some perturbations. Finally, most datasets had two or three libraries per condition. Library-level tests were therefore limited statistically. Changes in isoform use, such as intron retention, alternative exons or alternative 3^′^ ends, alter the intronic base or exonic density of the representative transcript without a change in kinetics, and are then reported as processing or half-life changes; intron heterogeneity flags such genes but does not separate the two.

These limitations also indicate how TreqRate is best used. Because it requires only rRNA-depleted total RNA-seq, it can be applied retrospectively to existing datasets, where it adds a kinetic layer to differential expression without new experiments. Four or more libraries per condition allow every estimate to be calibrated against pairs of libraries from the same condition, which in our analyses was the single most informative control, and spike-in RNAs would remove the capture ambiguity and the centering of global shifts.

In summary, TreqRate makes explicit which kinetic changes total RNA-seq can and cannot identify, and under which assumptions. By reporting two reconstructions, at both a global and a gene level, and the evidence that distinguishes them, it turns a single steady-state measurement into a set of testable statements about how gene expression changes are mechanistically produced.

## 4 Methods

TreqRate decomposes RNA dynamics into three observable components related to polymerase elongation, mRNA processing and half-life. These three interconnected components are calculated on the basis of minimal assumptions described below.

### 4.1 Kinetic Model of total RNA-seq Coverage

In order to assess RNA polymerase II elongation rate, we extend the steady-state residence-time model of SnapShot-seq [16] to compare transcriptional kinetics between different conditions. For gene *g* in condition *c*, let *S_gc_* denote the pre-mRNA synthesis rate, which can be described as the flux of RNA polymerase II entering productive elongation, *v_gc_* the elongation velocity, and *T_t,gic_* = *L_gi_/v_gc_* the time required to transcribe intron *i* of length *L_gi_*. Let *T_p,gic_* denote the intron processing time, from transcription of the 3^′^ splice site until removal of the intronic sequence (splicing and intron degradation), and *T_µ,gc_* the mature mRNA half-life. RNA containing position *x* ∈ [0*, L_gi_*] of an intron persists while the polymerase transcribes the remaining *L_gi_* − *x* nucleotides and for the subsequent processing time, so that the expected intronic read density in library *s* is

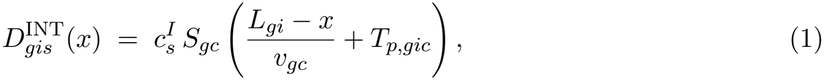

where *c_s_^I^* converts intronic RNA abundance into sequencing read density. Therefore, intronic coverage takes the form of a “guillotine” [16]: a blade that declines linearly from the 5^′^ to the 3^′^ end of the intron, with height *c_s_^I^ S*_gc_ *T_t,gic_*, resting on a position-independent base of height *c_s_^I^ S*_gc_ *T_p,gic_*. Exonic reads derive predominantly from mature mRNA, whose steady-state density is

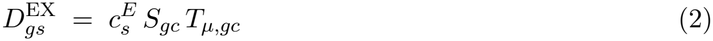

with a separate conversion factor *c_s_*^E^, because intronic and exonic reads derive largely from distinct RNA populations, which a library need not capture with equal efficiency.

### 4.2 Identifiability of Kinetic Changes

For each gene, TreqRate measures three quantities in every library: the blade height and base height of its intronic profiles (Eq. 1) and its exonic read density (Eq. 2). Writing Δ for the log_2_ change between two libraries, and noting that intron length is identical in both, the three observed changes are

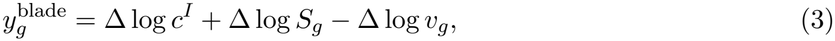

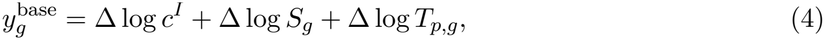

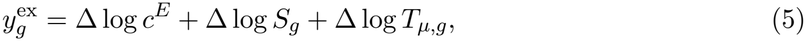

where *T_p,g_* denotes the effective processing time of a gene’s introns. Library factors are shared by all genes of a library pair, so Δ log *c^I^* cancels from any difference between intronic quantities, whereas exonic and intronic quantities differ by a constant *κ* = Δ log *c^E^* − Δ log *c^I^*.

Notably, the kinetic system contains four unknown changes, (Δ log *S_g_,* Δ log *v_g_,* Δ log *T_p,g_,* Δ log *T_µ,g_*) but only three observations. The system therefore cannot be closed by additional data from the same experiment, unless an assumption is made regarding the stability of one of the kinetic quantities (mRNA processing, mRNA half-life) between conditions. TreqRate addresses this need in two alternative forms.

### 4.3 Dual Assumption Reconstruction

To address the identifiability limitation, TreqRate reconstructs kinetic changes under two alternative assumptions. *Anchor A* assumes unchanged intron processing time (Δ log_2_ *T_p,g_* = 0), such that changes in the intronic base reflect changes in productive transcriptional input. *Anchor B* assumes unchanged mature mRNA half-life (Δ log_2_ *T_µ,g_* = 0), such that changes in exonic abundance instead reflect transcriptional input. Under these assumptions, the corresponding elongation rate estimates are

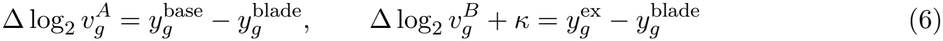

and each anchor attributes the remaining difference between base and exonic changes to the quantity that the other assumption holds fixed (half-life under Anchor A, processing time under Anchor B). Under Anchor A both terms are intronic, so library factors cancel and the elongation change is absolute. Under Anchor B it retains *κ*, which cannot be separated from a genome-wide change in half-life without assuming that most genes are unchanged. Thus, the Anchor B-derived elongation rate changes are absolute, assuming the capture change is near zero.

The two reconstructions differ by the anchor gap,

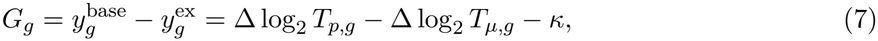

which is also equal to the difference between the two inferred elongation changes. The gap therefore reflects the relative contributions of intron processing and mature RNA half-life, together with differential library capture. A small gap indicates agreement between the two reconstructions, whereas a large gap indicates greater dependence on the kinetic assumptions.

TreqRate does not apply conventional between-library normalization to its kinetic observables, because such normalization can suppress genuine genome-wide shifts in RNA abundance [31]. Instead, library factors are canceled algebraically in the elongation contrasts, while the remaining exonic-to-intronic capture ambiguity is explicitly retained.

### 4.4 Annotation and Read Coverage

For each protein-coding gene, a single representative transcript is selected by TreqRate from an input GTF file (MANE Select, otherwise Ensembl canonical), and introns of at least 250 bp are defined as sequences between annotated exons, and ranked in transcription order. These introns define the base and exonic intervals used below. For blade estimation, gene bodies longer than 5 kb are divided into consecutive 500 bp bins, and bins overlapping more than one annotated gene on either strand are removed.

Library strandedness and read layout are automatically inferred per library from the input BAM file, based on the orientation of reads relative to annotated genes. Strand-specific coverage is then counted either using a custom counter (base and exons) or BEDTools (binned coverage for blade) [45].

### 4.5 Blade Signal Calculation

#### Intron Selection

As mentioned above, the blade signal is derived from a characteristic intronic sawtooth pattern, which arises from co-transcriptional splicing. Thus, blade estimation requires intronic regions whose coverage follows the predicted linear decline, uninterrupted by exonic signal, alternative splice sites or changes in coverage profile shape. TreqRate selects such regions for each gene using a data-driven optimization framework.

TreqRate automatically selects introns from which the blade signal will be calculated in the following way. The original search space, defined by all annotated splice sites of each gene, is restricted to active splice sites, i.e. those showing an exonic coverage peak or an upward coverage reset in the dataset, which indicates that they are used. Pairs of nearby splice sites define the boundaries of candidate introns, where a candidate can span short exons, allowing the formation of merged, non-annotated introns, if there is no coverage between them. Within each candidate, bins flanking annotated splice sites with coverage well above the candidate median are masked as exonic signal, leaving predominantly intronic coverage.

Each candidate *r* of at least 15 bins (7.5 kb) is then scored by its deviation from a straight declining line, combining residual distance, correlation and monotonicity, into a shape score *s_r_*, averaged over libraries (lower is better). To calibrate this score against noise, every candidate is also scored after block-wise shuffling of its own bins, which keeps local correlation between bins but removes any slope. To select the best set of regions, TreqRate minimizes for each gene the objective

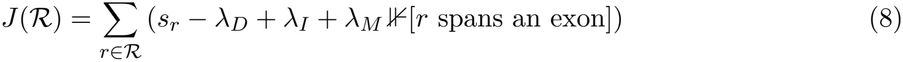

over sets R of non-overlapping candidates with at least two members, where *s_r_* is the shape score of candidate *r*, *λ_D_* is the cost of leaving a candidate unselected, set to the 10th percentile of the shuffled scores in the dataset, *λ_I_* a per-intron cost discouraging fragmentation and *λ_M_* an additional cost for spanning exons. Therefore, a candidate enters the selection if its correspondence with the expected shape is substantially better than the cost of dropping it. The objective is minimized using beam search jointly across all libraries, so each gene uses the same regions in every condition. Additional settings and implementation details are listed in Supplementary Table S2.

#### Blade Height Estimation

Following intron selection, the coverage profiles are prepared for linear regression. High coverage bins near internal annotated splice sites, previously identified and masked, are excluded from fitting. To further reduce exonic bleed-through and boundary effects, one bin is additionally removed from each end of every selected intronic region. For each selected intron *i* of gene *g*, and library *s*, the remaining coverage is fitted independently by ordinary least squares:

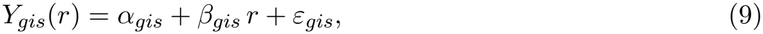

where *Y_gis_*(*r*) is the intronic read count at relative position *r* ∈ (0, 1), and *β_gis_* is the fitted slope. Because the blade declines linearly from its full height at the 5^′^ splice site to zero at the 3^′^ splice site, the slope over relative position directly estimates the blade height 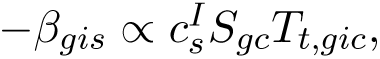 where the base contributes only to the intercept.

To ensure compatibility between conditions, the same set of introns is used across all libraries, retaining genes with at least two eligible introns. The gene-level blade signal is defined as the unweighted arithmetic mean of the log_2_-transformed blade heights

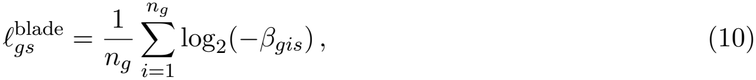

where *n_g_* is the number of kept introns. The blade change between libraries *s* and *s*^′^ is then calculated as

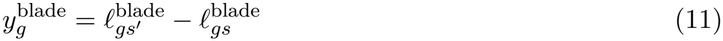

### 4.6 Base Estimation

The intronic coverage base is estimated from the positions of individual intronic reads, rather than from binned coverage. For every intron of the selected representative transcript (Section 4.4), reads with at least 20 aligned bases inside the intron are collected after QC filtering and each read is assigned the relative position *r* ∈ [0, 1] of its aligned intronic bases in the direction of transcription. Under Eq. 1, and as described in [46], the density of read positions along an intron is a mixture of a uniform component (the base) and a linearly declining component, the blade

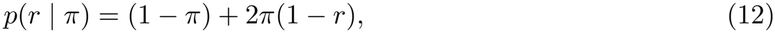

where *π* is the fraction of intronic reads originating from the blade. *π* is then estimated per intron and library by maximum likelihood on [0, 1], and the base signal is obtained as *F* = (1 − *π*) *n*, where *n* is the number of intronic reads.

An intron is retained only if it has at least 200 reads and a non-zero fitted base (*π̂* *<* 1) in every library. The base level of gene *g* in library *s* is the mean over its *m_g_* ≥ 1 selected introns,

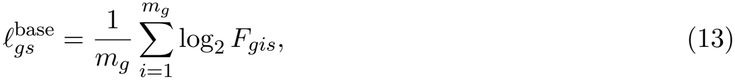

Since the base is estimated from read positions over entire annotated introns, it does not require the long, cleanly declining introns used for the much harder blade estimation, and can use a broader intron population.

After estimation of the base for each library, the cross-condition change is defined as:

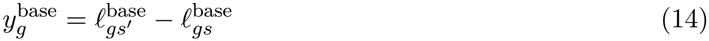

### 4.7 Exonic Density Estimation

Exonic density (Eq. 2) is measured as the number of fragments derived from the exons of the representative transcript, combining the two mates of a paired-end read into one fragment. After applying the same QC filters as for the base, fragments with at least 20 aligned exonic bases and a unique gene assignment are retained. Since exonic intervals also contain pre-mRNA, fragments with at least 10 aligned bases in a constitutive intron, or in the 1 kb read-through window downstream of the annotated 3^′^ end are excluded. Constitutive introns are defined as the introns of the representative transcript minus any sequence that is exonic in another annotated transcript, so that mature reads of alternative isoforms are retained.

Genes with at least 20 retained fragments in every library are used. The exonic level is

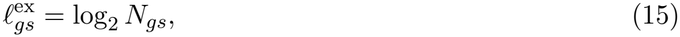

and the change between the two libraries is

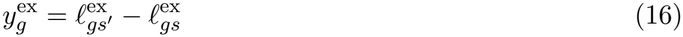

where *N_gs_* is the number of retained fragments.

### 4.8 Gene-level Changes and Statistical Analysis

For each gene, five quantities are produced and tested: initiation under both anchors, elongation under both anchors, and the anchor gap. Initiation levels retain the library conversion factors and are therefore relative to the median of a reference gene set shared by both anchors. Elongation and gap levels are not centered, and can thus report global shifts, since depth is algebraically removed.

Each quantity is analyzed with limma [47], fitting a linear model with condition as the only factor to the levels of all libraries, without assuming pairing or batch structure. Variances are moderated by empirical Bayes [48] with a robust prior [49] trending on abundance, measured by the mean level of each quantity’s noisiest observable (intronic base for Anchor A initiation and the gap, exonic density for Anchor B initiation, blade for elongation). Uncertainty therefore derives from biological replicates, rather than technical standard errors. P-values are then adjusted within each quantity [50], and changes at FDR *<* 0.05 are called significant.

The genome-wide elongation change is estimated from the median elongation level of each library over all tested genes, as the difference between the mean of library medians of the two conditions. Its confidence interval is obtained from a two-sample *t*-test on the library medians.

### 4.9 Intron Heterogeneity

Under the kinetic model (Eq. 1), initiation, elongation velocity and mature mRNA half-life are shared across a gene, whereas processing time can differ between individual introns. Consequently, changes in intronic base abundance that vary between introns of the same gene provide evidence of intron-specific regulatory changes, independently of gene-wide transcriptional input and common library factors. Such intron-specific changes in the base can reflect altered processing, but also changes in isoform composition that alter the amount of intronic sequence retained in mature RNA, for example through intron retention or alternative 3^′^ end isoforms. Thus, heterogeneity indicates intron-specific changes in residence, without by itself identifying their cause.

To quantify this heterogeneity, TreqRate uses the estimated intronic base abundance (*F_gis_*= (1 − *π̂_gis_*)*n_gis_*) (Section 4.6), retaining introns with at least 200 reads and a non-zero fitted base in every library, and genes with at least two eligible introns. Differential intron responses are tested using limma-voom [51] and diffSplice with robust empirical Bayes moderation. Library sizes are TMM-normalized for voom; because the test compares introns of the same gene, normalization does not affect it. For each gene, an *F*-test assesses whether the changes in base abundance differ between its introns, with Benjamini–Hochberg correction across genes.

To quantify the magnitude of heterogeneity independently of statistical significance, the deviation of each intron from its gene’s average response is calculated as:

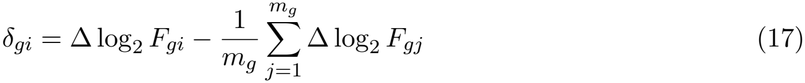

where Δ log_2_ *F_gi_* denotes the fitted treatment versus control log_2_ fold change, and *m_g_* is the number of tested introns. Gene-level heterogeneity is then summarized by the standard deviation of these deviations. This represents the observed spread of intronic changes within a gene.

### 4.10 Heterogeneity-anchor gap Association and Decomposition

To investigate whether intron heterogeneity is associated with disagreement between the two kinetic system reconstructions, TreqRate uses a held-out-library approach. For each control-treatment library pair, intron heterogeneity is estimated from the remaining biological replicates, while the anchor gap is independently calculated from the held-out pair. Genes are then divided into quartiles, according to their heterogeneity, measured by the gene-level diffSplice F-statistic, and the median anchor gap of each quartile is compared with that of the lowest-heterogeneity quartile, eliminating the common library-specific capture offset. In designs with two libraries per condition, the diffSplice test cannot be fitted on the remaining libraries; heterogeneity is then ranked by the standard deviation of intron deviations (Eq. 17), computed from the complementary control–treatment pair, so that heterogeneity and gap are still estimated from disjoint libraries.

Associations are summarized by the difference in median anchor gap between the most and least heterogeneous quartiles, and by rank correlations. Because a heterogeneity-anchor gap association can arise from changes in either intron processing time or mature mRNA half-life (due to stabilization of differential transcripts), TreqRate decomposes it into its two components. Writing Δ*F* and Δ*E* for the changes in intronic base and exonic density of a gene in the held-out pair (Eqs. 4–5), the anchor gap is *G* = Δ*F* − Δ*E*, and for each heterogeneity quartile *k*, TreqRate reports the median of each component relative to the least heterogeneous quartile,

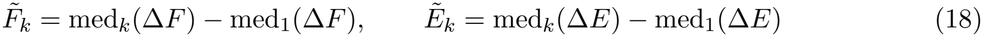

Library capture factors are common to all genes of a library pair, and cancel in these differences. Under the TreqRate steady-state model, *F̃_k_* reflects differences in transcriptional input and intron residence between the quartiles, and *Ẽ_k_* differences in transcriptional input and mature RNA half-life. A gap trend carried by the intronic base, with the exonic component near zero, therefore indicates that the heterogeneous genes differ in intron residence, while a trend carried by exonic density indicates that they differ in mature-RNA half-life. Parallel changes in both components, with no gap trend, indicate differences in transcriptional input, and changes in both components in opposite directions indicate a mixed contribution.

### 4.11 Full per-gene kinetic decomposition

The dual-anchor reconstruction provides two conditional estimates of kinetic changes for each gene, depending on whether intron residence time or mature mRNA half-life is assumed to remain unchanged. To characterize the heterogeneous kinetic regulation underlying the transcriptome-wide response, TreqRate applies a per-gene decomposition following the gene-level statistical analysis (Section 4.8). The decomposition does not refit the kinetic model, and uses the previously estimated statistics to assign each gene a primary kinetic interpretation, complementing the global effect estimates.

The decomposition is restricted to genes whose base change was estimated from at least two introns and that have an exonic level. Benjamini–Hochberg false discovery rates are recomputed within this set, separately for each test. Because of the identifiability limits of the kinetic model, the four kinetic changes cannot all be separated at the gene level. The raw anchor gap *G_g_* quantifies the discrepancy between changes in the base and mature exonic levels, independently of initiation and library depth; however, attribution of this discrepancy to either processing or half-life requires determining which of the two components carries it. Unlike their difference, the individual base and exonic changes depend on their respective library factors, so attribution requires centering each component on the shared reference genes, yielding the gene-specific gap

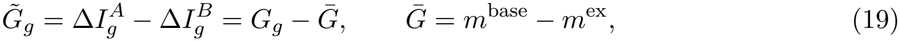

where Δ*I_g_^A^* and Δ*I_g_^B^* are the centered initiation changes under the two anchors, and *m*^base^ and *m*^ex^ are the medians over the reference genes. Centering removes both shared biological changes and gene-independent differences in intronic and exonic RNA capture from the gene-specific attribution. The model-wide gap *Ḡ* is interpreted only at the transcriptome-wide level using the heterogeneity axis decomposition, whereas the gene-specific gap *G̃_g_* is used to attribute kinetic changes that deviate from the shared response. The two analyses are therefore complementary, distinguishing global kinetic remodeling from the heterogeneous regulation of individual genes.

For genes with a significant gene-specific gap, kinetic attribution is based on the signed base share

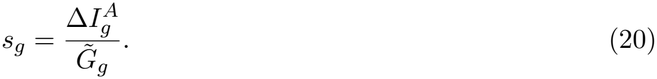

Because Δ*I_g_^A^* is derived from the base and Δ*I_g_^B^* from the exonic level, a relative change in processing time alone appears only in Δ*I_g_^A^* (s_g_≈1), whereas a relative change in mRNA half-life alone appears only in Δ*I_g_^B^* (s_g_≈1). Thus, genes with *s_g_* ≥ 2*/*3 are classified as processing-driven, while genes with *s_g_* ≤ 1*/*3 as half-life-driven, and the rest as mixed. Values outside [0, 1] arise when both components move in the same direction and their shared part is then attributed to initiation change. Each call is reported under the anchor whose stability assumption is retained at the gene-specific level: processing genes are assigned a processing-time change of *G̃_g_* and initiation change Δ*I_g_^B^* (Anchor B); half-life genes a half-life change of −*G̃_g_* and initiation change Δ*I_g_^A^* (Anchor A).

Genes without a detected gene-specific gap are classified as elongation if both anchor-specific elongation estimates are significant with the same sign, since a blade change relative to the base and exonic level cannot arise from initiation alone. Otherwise, genes are classified as *initiation* if both centered initiation estimates are significant with the same sign, consistent with a shared synthesis change. All remaining genes receive no call. For these groups, initiation is reported as the mean of the two anchors. Genes with a significant raw gap but a nonsignificant gene-specific gap are flagged separately, as candidates for following the shared response.

Because the origin of *Ḡ* cannot be resolved at the gene level, elongation is reconstructed under two scenarios, attributing *Ḡ* entirely to processing (*p*) or to mRNA half-life or differential capture (*µ*):

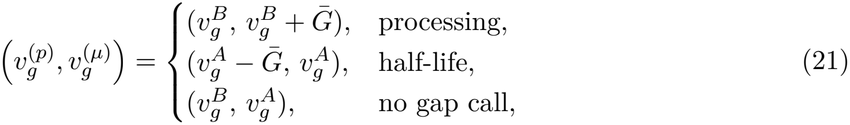

where *v_g_^A^* and *v_g_^B^* denote the elongation changes of Eq. 6. Elongation is reported at the midpoint of the two scenarios, and not for mixed genes. Each kinetic step is thus reported at the level the data identify: synthesis, processing and half-life relative to the typical gene, and elongation as an absolute change. Its direction is anchor-independent for elongation calls, because both scenario endpoints are significant with the same sign, while its magnitude is known only within an interval of width |*Ḡ*|.

The decomposition assigns one primary kinetic interpretation per gene without excluding concurrent regulation of other steps. It thus complements the global kinetic analysis by revealing how individual genes or groups of genes are differentially regulated, identifying those that reinforce, attenuate or counteract the transcriptome-wide response.

### 4.12 Datasets and read processing

We analyzed six public rRNA-depleted total RNA-seq datasets (Supplementary Table S4; Data availability): slow RNA polymerase II (R749H) and wild-type HEK293 cells [20]; K562 cells treated with pladienolide B or DMSO for 1 h [25]; HEK293 cells treated with SMG1i or DMSO for 8 h, whose TimeLapse-seq libraries were analyzed as total RNA-seq without using nucleotide conversions [29]; SH-EP/TET21/N cells expressing an empty vector, wild-type MYC, ΔMB0 or ΔMBII MYC [38]; four senescence models [41]; and six cancer cell lines treated with 1 *µ*M STM3675 or DMSO [44]. All libraries were paired-end, except the METTL3 panel (single-end, 100 nt). Where a library had been sequenced in several runs, the runs were merged before alignment (MYC, two to four runs per library). Reads were trimmed with fastp (v1.3.6, v0.24.0 for SMG1i, MYC and METTL3, with adapter detection for paired-end reads) [52] and aligned with STAR (v2.7.11b; default alignment parameters) [53] to the soft-masked GRCh38 primary assembly, using an index built with the Ensembl release 115 gene annotation (splice junction overhang 100). Alignments were coordinate-sorted and stored as CRAM with SAMtools (v1.19.2) [54]. TreqRate used the Ensembl 115 annotation restricted to the primary chromosomes. SRA run accessions, sequencing depth, alignment rates and intronic signal of every library are given in Supplementary Data 1 and summarized per comparison in Supplementary Table S4; software versions are listed in Supplementary Table S5. TreqRate was run with the same fixed parameters on every dataset (Supplementary Table S2).

Analyses performed on TreqRate outputs are described in the Supplementary Notes: the benchmark against exon-intron split analysis and its TT-seq and EZbakR references (Supplementary Notes 6 and 7).

### Use of artificial intelligence

Large language models (ChatGPT and Claude) were used to assist with manuscript grammar, readability and flow, data cleaning, and code implementation and debugging. All AI-assisted outputs were reviewed and verified by the authors, who take full responsibility for the scientific content, results and conclusions of this study.

## Data Availability

All sequencing data analyzed in this study are publicly available from the Gene Expression Omnibus: slow RNA polymerase II and wild-type cells, GSE288524 [20]; pladienolide B and DMSO-treated K562 cells, GSE148433 [25], including the TT-seq libraries of the same treatment, and the major-transcript annotation used in Supplementary Note 6; SMG1 inhibitor and DMSO-treated cells (TimeLapse-seq libraries), GSE289489 [29]; SH-EP/TET21/N cells expressing empty vector, wild-type MYC, ΔMB0 or ΔMBII MYC, GSE117407 [38]; senescence models in WI-38, IMR-90 and HUVEC cells, GSE130727 [41]; and six cancer cell lines treated with DMSO or 1 *µ*M STM3675, GSE312942 [44]. The SRA run accessions of every library, with sequencing depth, alignment and intronic signal, are listed in Supplementary Data 1. The MYC-dependence ranking was taken from [39], m^6^A site maps (GLORI) from [44], EZbakR synthesis and degradation estimates and the long-read isoform annotation from [29] and senescence differential expression from [41]. Source data for every figure panel, Supplementary Figure and Supplementary Table S4 (tab-separated files, one Excel workbook per item), together with Supplementary Data 1, are deposited at Zenodo (doi:10.5281/zenodo.25384786).

## Code Availability

TreqRate is available at https://github.com/ioulioskon/TreqRate under the GNU General Public License v3.0 or later. The software release accompanying this study (v1.0.1) is archived at Zenodo (doi:10.5281/zenodo.25384786), together with a Docker image providing the software environment, an example dataset (chromosome 1 of the R749H and wild-type libraries) with reference outputs for verifying an installation, and the configuration files, the analysis and figure code, and the source data from which every figure and table is regenerated.

## Competing interests

The authors declare no competing interests.

## Supplementary Information

**Supplementary Figure S1:**
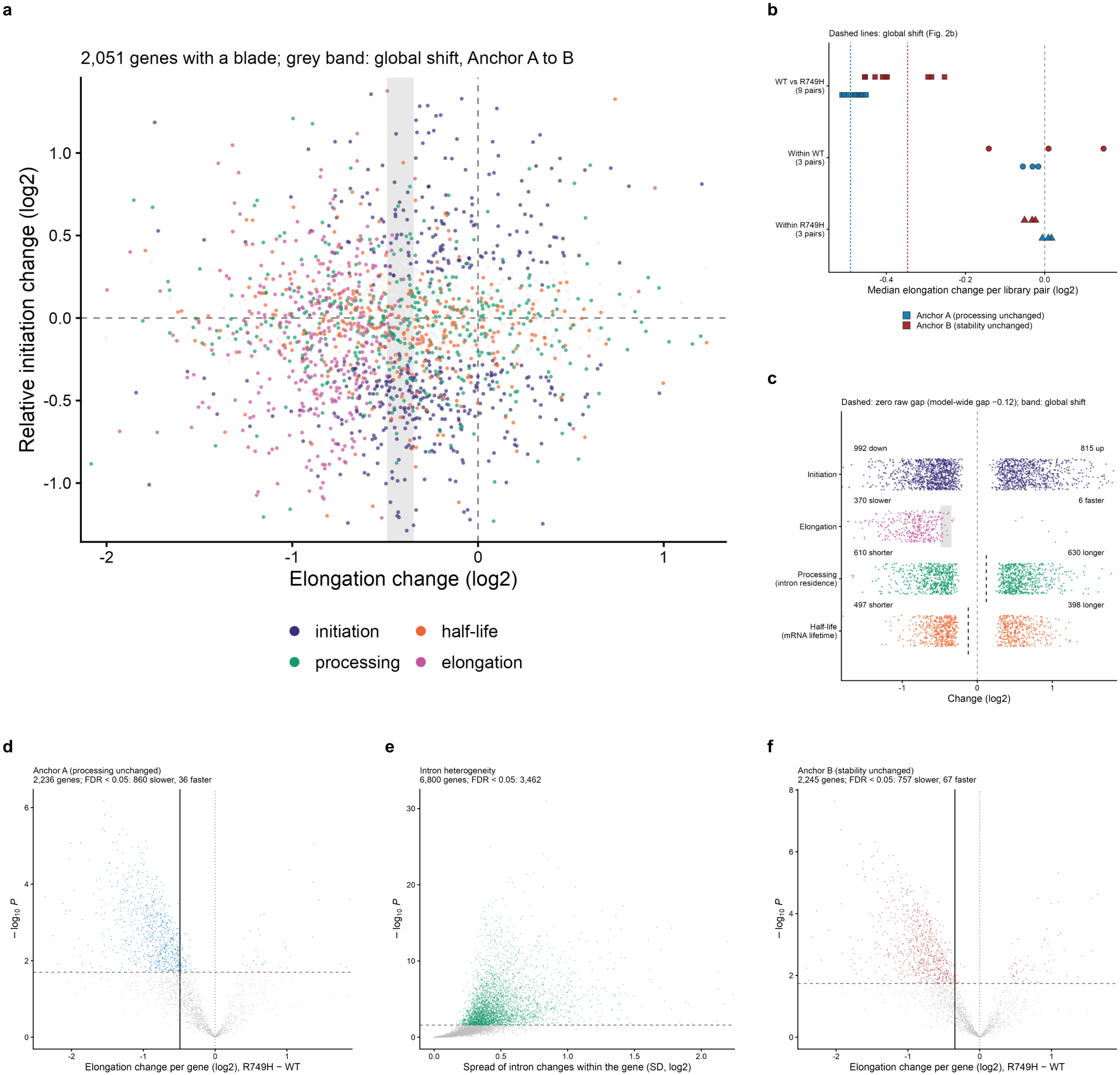
TreqRate output for the slow RNA polymerase II mutant. R749H versus WT, HEK293 cells, three replicates per condition. **a,** Per-gene kinetic map: elongation change (midpoint of the two scenarios for the model-wide gap; Methods) against relative initiation change, for genes with a fitted blade, colored by the kinetic step assigned in the gene-level decomposition. Grey band, global elongation shift from Anchor A to Anchor B (Fig. 2b). **b,** Median elongation change per library pair under Anchor A (blue) and Anchor B (red) for the nine R749H-WT pairs and the three within-condition pairs of each condition. Dotted lines, global shifts (Fig. 2b). **c,** Per-step change of genes assigned to each kinetic step (FDR *<* 0.05, within the gene-level set: intronic base on at least two gated introns and an exonic level), split by direction; numbers, genes per direction. Initiation, processing and half-life are relative to the typical gene, elongation is absolute. Dashed black lines, value at which the raw anchor gap is zero (the model-wide gap is printed above the panel); grey band on the elongation row, global shift from Anchor A to Anchor B. **d,f,** Per-gene elongation change under Anchor A (**d**) and Anchor B (**f**) against − log_10_ *P* (limma); colored, FDR *<* 0.05; dashed line, *P* at FDR = 0.05; solid line, global shift under that anchor; dotted line, zero. Number above the panels, tested and significant genes. **e,** Within-gene intron heterogeneity: standard deviation of the intron deviations from the gene’s mean change in intronic base (Eq. 17) against − log_10_ *P* of the diffSplice gene-level *F*-test; green, FDR *<* 0.05, dashed line, *P* at FDR = 0.05.

**Supplementary Figure S2:**
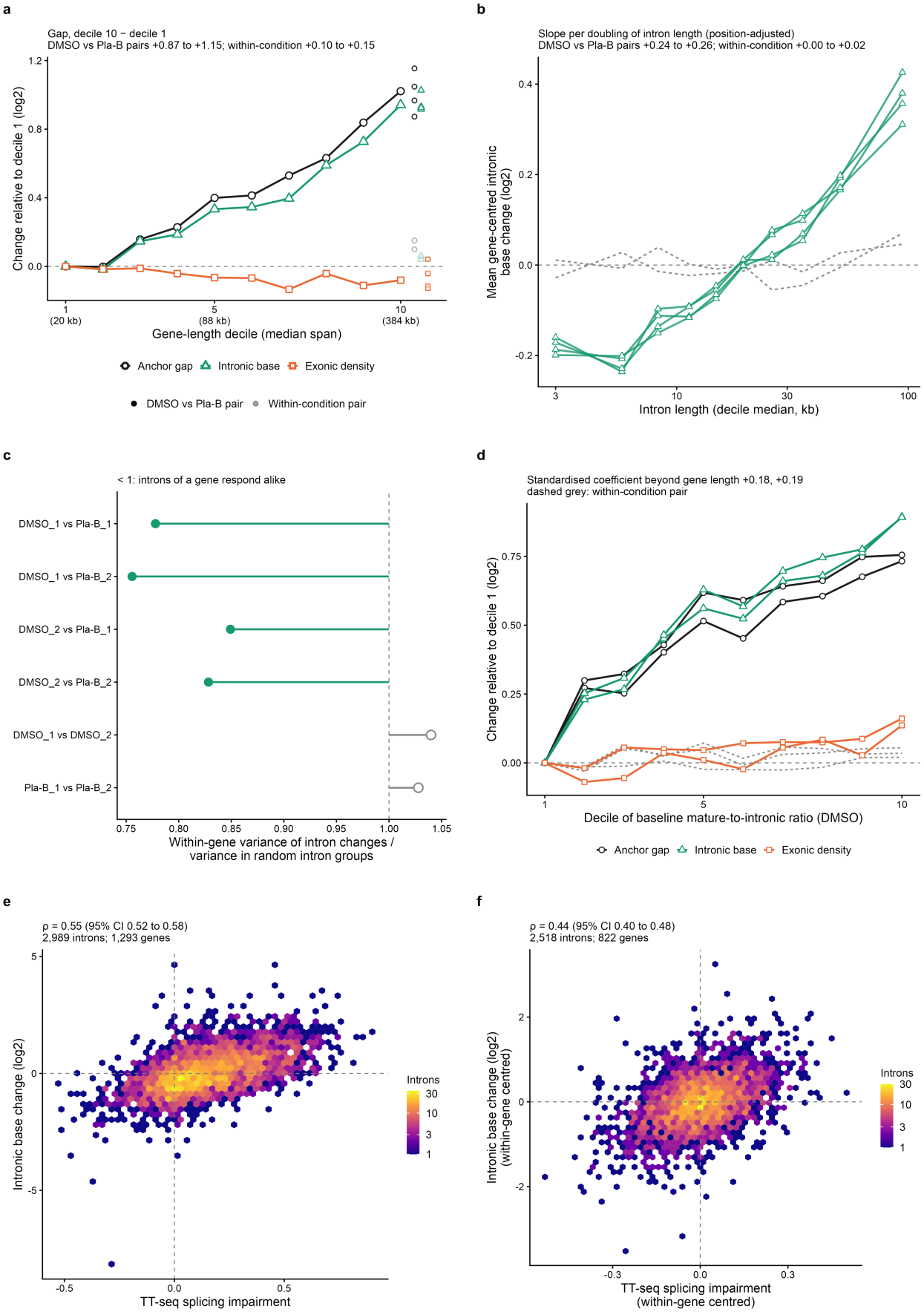
Gene and intron features under splicing inhibition. Pladienolide B versus DMSO, 1 h, K562 cells, two replicates per condition. **a,** Change in anchor gap (black circles), intronic base (green triangles) and exonic density (orange squares) by decile of gene length (median gene span below the axis), relative to the shortest decile. Lines, estimates from all libraries; points at the longest decile, individual DMSO versus Pla-B pairs and within-condition pairs. **b,** Intronic base change centered on the mean change of the introns of each gene, averaged by decile of intron length (median length, log scale), for each DMSO-Pla-B pair (green) and within-condition pair (dashed grey). Text, slope per doubling of intron length, adjusted for relative intron position. **c,** Mean within-gene variance of intronic base changes divided by the mean variance in randomly assigned intron groups of the same sizes (200 permutations), per library pair. Dashed line, 1, if introns of a gene respond no more alike than randomly grouped introns. **d,** Change in anchor gap, intronic base and exonic density by decile of the baseline mature-to-intronic density ratio, estimated from one DMSO library, relative to the lowest decile. Changes were measured in library pairs that do not include the baseline library. Dashed grey, within-condition pair. Text, standardized regression coefficient of the baseline ratio for the anchor gap, adjusted for gene length. **e,** Association between TreqRate intronic base change and loss of splicing completion measured independently by TT-seq. Splicing impairment is the difference in splice-acceptor completion between DMSO and Pla-B (2989 introns, 1293 genes). **f,** The same association after centering both measurements on their respective within-gene means (2518 introns, 822 genes). Spearman correlation with 95% confidence intervals from bootstrap resampling of genes (2000 resamples).

**Supplementary Figure S3:**
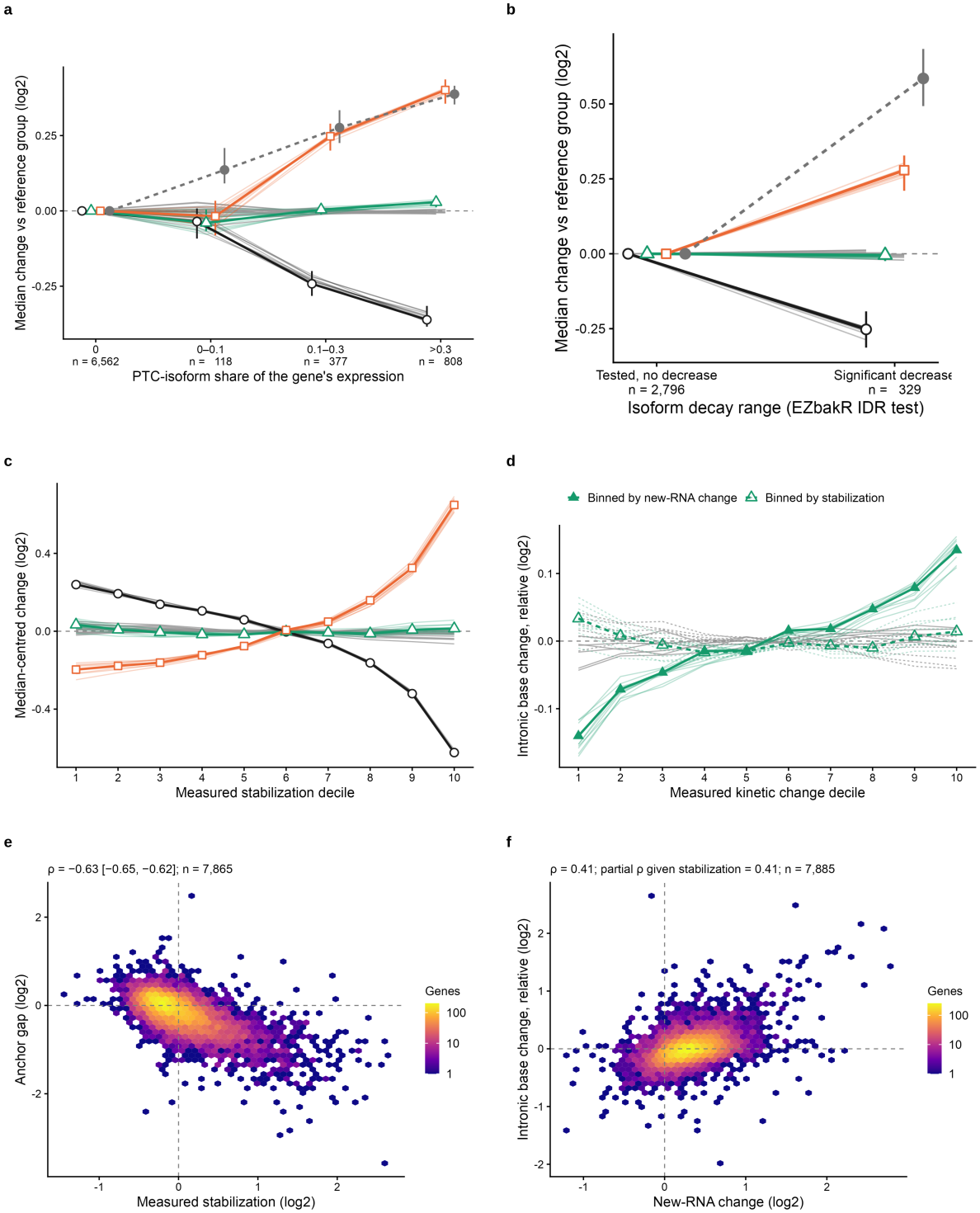
Under NMD inhibition, the anchor gap is concentrated in NMD targets, and follows independently measured changes in mRNA stability, whereas the intronic-base-derived initiation estimate follows measured synthesis. TreqRate estimates from SMG1i versus DMSO total RNA-seq (HEK293 cells, three replicates per condition), compared with gene-level estimates from the same libraries, derived by metabolic labeling with EZbakR [29]. Measured stability change is log_2_(*k*_deg,DMSO_*/k*_deg,SMG1i_), so positive values indicate stabilization under SMG1i. Anchor gap (black) = intronic base change (Δ*F*, green) − exonic density change (Δ*E*, orange). In **a-d**, bold lines show estimates from all libraries, thin colored lines each of the nine DMSO-SMG1i library pairs, and dashed grey lines each of the six pairs of libraries from the same condition. **a,** Genes stratified by the fraction of their expression contributed by isoforms containing a premature termination codon (PTC), from the long-read annotation of [29] (0, *n* = 6562; 0 − 0.1, *n* = 118; 0.1 − 0.3, *n* = 377; *>* 0.3, *n* = 808). **b,** Genes with a significant decrease in isoform decay range (IDR) under SMG1i (FDR *<* 0.05, *n* = 329), compared with tested genes without a decrease (*n* = 2796). In **a** and **b**, values are medians relative to the reference group (genes without PTC isoforms in **a**; genes without an IDR decrease in **b**), with bootstrap CIs of the difference (genes resampled within groups, 2000 resamples). Grey filled circles (dashed lines): measured gene-level stability change. In genes with isoform-specific decay, this gene-level measure depends on how isoform decay rates are averaged (IDR-decrease genes +0.59 rate-weighted, +0.17 abundance-weighted), and the exonic change lies between the two. **c,** Median-centered anchor gap, intronic base and exonic density change across deciles of measured stabilization (*n* = 7865): exonic density rises and the gap falls with stabilization, whereas the intronic base remains flat. **d**, Median intronic base change across deciles of measured synthesis change (filled triangles, solid line) and of measured stability change (open triangles, dashed line); the base follows synthesis but not stability. **e**, Per-gene anchor gap versus measured stability change (Spearman *ρ* = −0.63, 95% CI −0.65 to −0.62; *n* = 7865). **f**, Centered initiation estimates under Anchor A (intronic base, centered on reference genes) versus measured change in newly synthesized RNA (*ρ* = 0.41, 95% CI 0.39 to 0.43; partial *ρ* given stability change, 0.41; *n* = 7885). In **e** and **f**, colour shows the number of genes per hexagon, and CIs are 95% percentile bootstrap intervals over genes (2000 resamples). The two gene sets differ slightly because EZbakR synthesis and degradation estimates cover different genes.

**Supplementary Figure S4:**
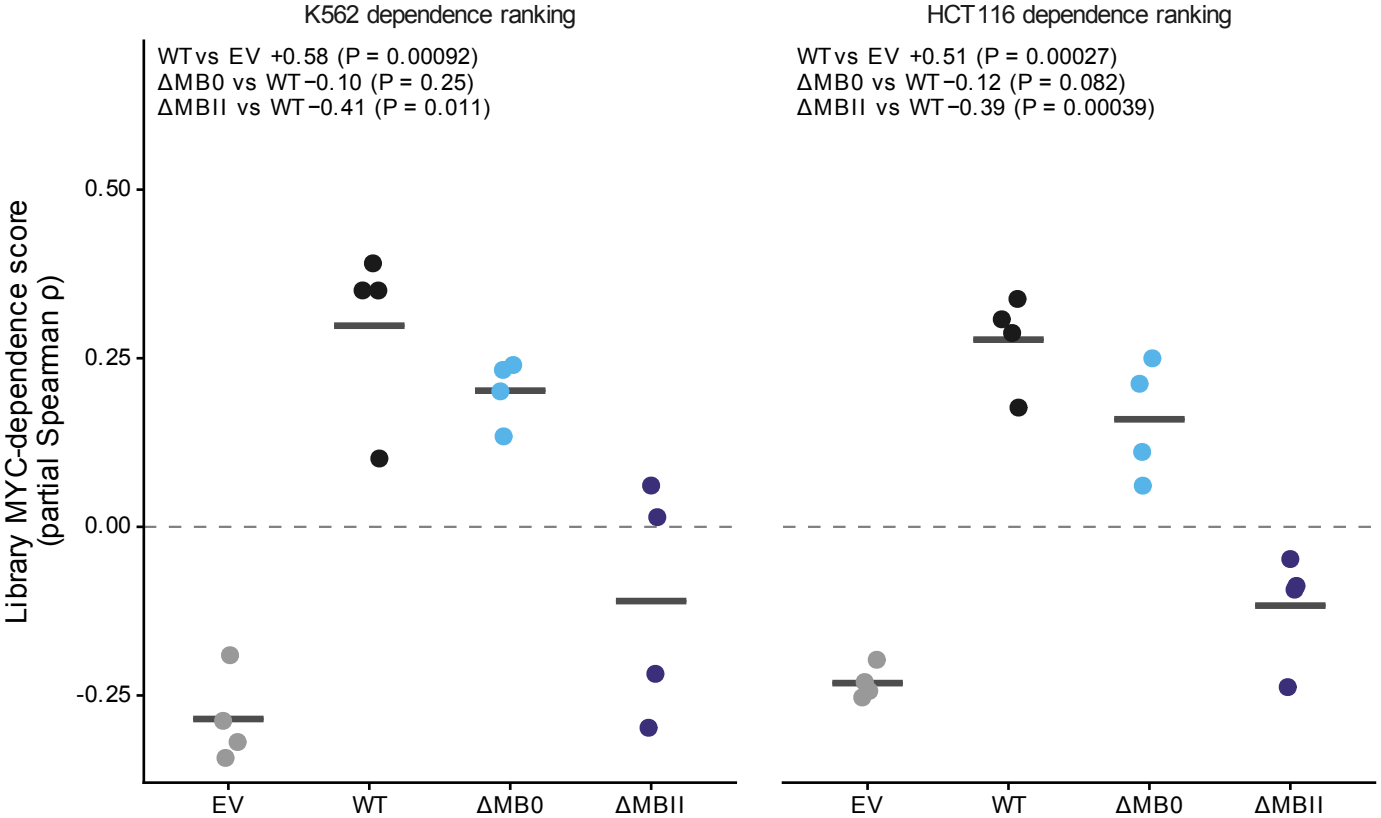
Library-level MYC-dependence scores. For each library, partial Spearman correlation between its exonic deviation from the mean of all 16 libraries and MYC dependence (K562 or HCT116 ranking), given the gene’s mean exonic level. Points, libraries (four per condition); bars, condition means. Text, difference in mean score and two-sided Welch *t*-test *P* for each contrast.

**Supplementary Figure S5:**
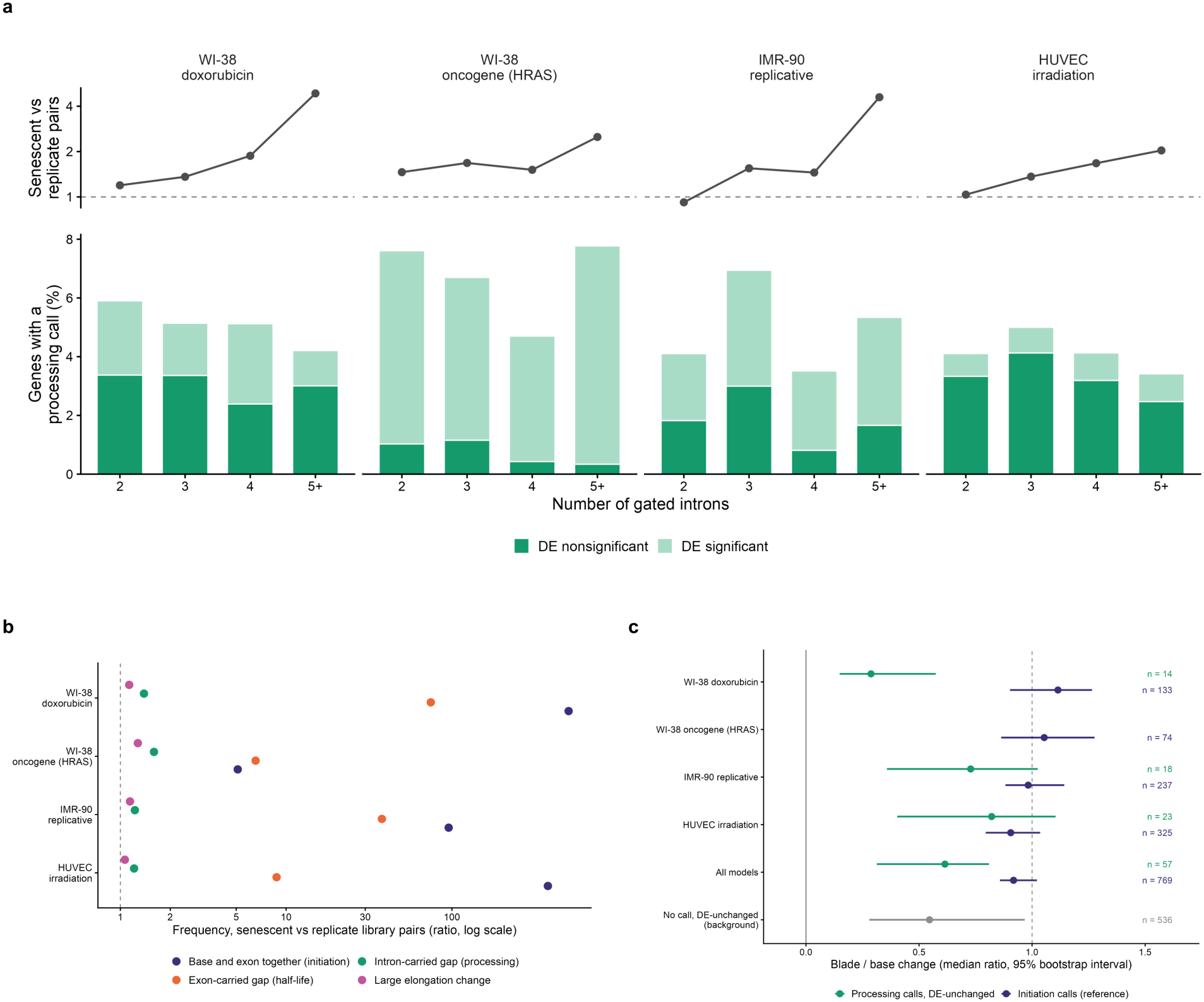
Reliability of per-gene calls in senescence. Four senescence models as in Fig. 5. **a,** Processing calls by the number of gated introns per gene. Top, frequency of the intron-carried pattern (gene-specific anchor gap above 0.5 log_2_ units, at least two-thirds carried by the intronic base), in senescent-control library pairs, relative to within-condition pairs; dashed line, 1. Bottom, genes with a processing call (% of genes in each class), split by differential expression status in Casella et al. (FDR 0.15). **b,** Frequency of four per-gene patterns in senescent-control library pairs, relative to within-condition pairs (log scale), all gene-relative and per library pair: intronic base and exonic density changing together (both initiation estimates above 0.5 log_2_ units with the same sign, and an anchor gap smaller than half the smaller of the two; initiation type), exon-carried gap (gap above 0.5, at least two-thirds on exonic density; half-life type), intron-carried gap (gap above 0.5, at least two-thirds on the intronic base; processing type) and large elongation change (elongation under Anchor A above 0.5). **c,** Ratio of the median blade change to the median intronic base change in senescent-control pairs, each gene’s changes sign-aligned to its base change, for processing calls without differential expression (green) and initiation calls (indigo; reference in which blade and base should change together), in the two highest intronic coverage quintiles. Grey, genes without a call and without differential expression. Bars, 95% percentile bootstrap intervals over gene-model observations (2000 resamples); n, gene-model observations. Models with fewer than five processing calls (WI-38 oncogene-induced) show the reference only. Solid line, 0 (processing only); dashed line, 1 (blade changes as much as base).

---

**Supplementary Table S1:**
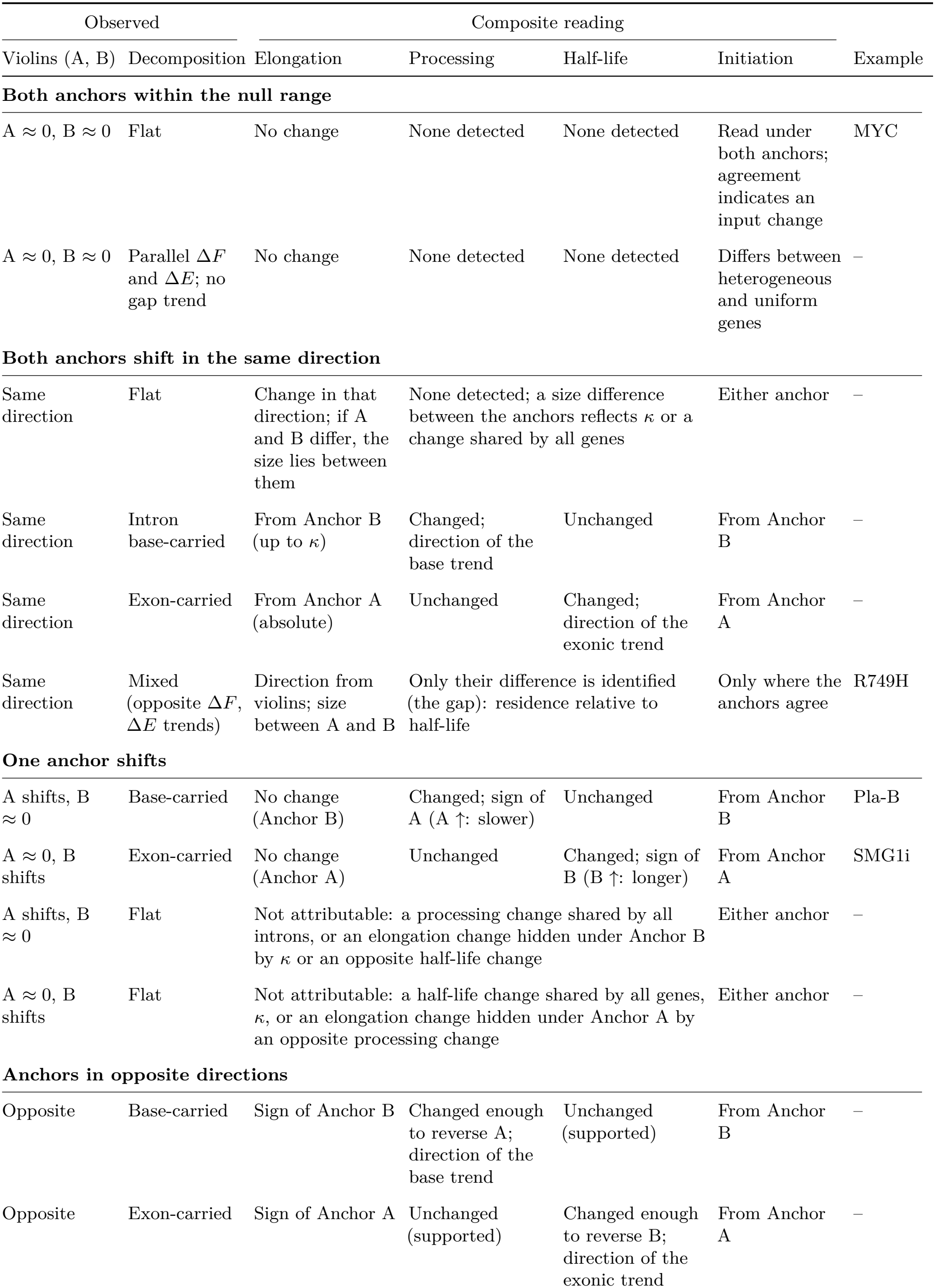
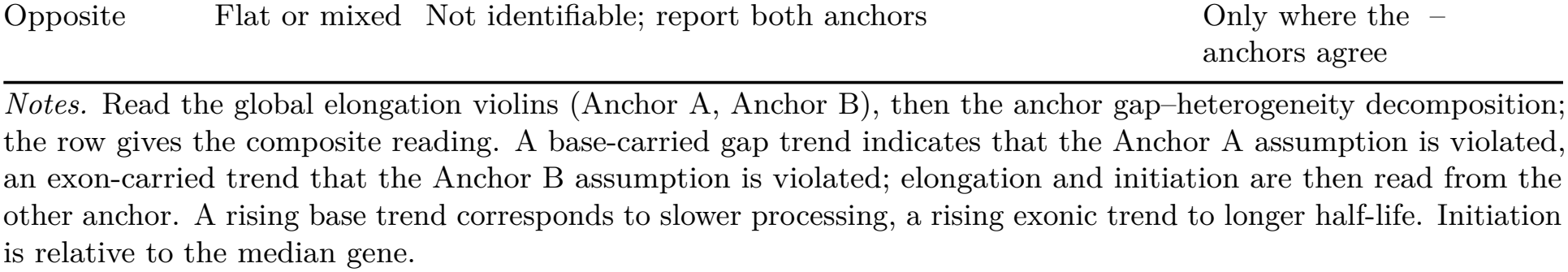
Composite reading of TreqRate results.

**Supplementary Table S2:**
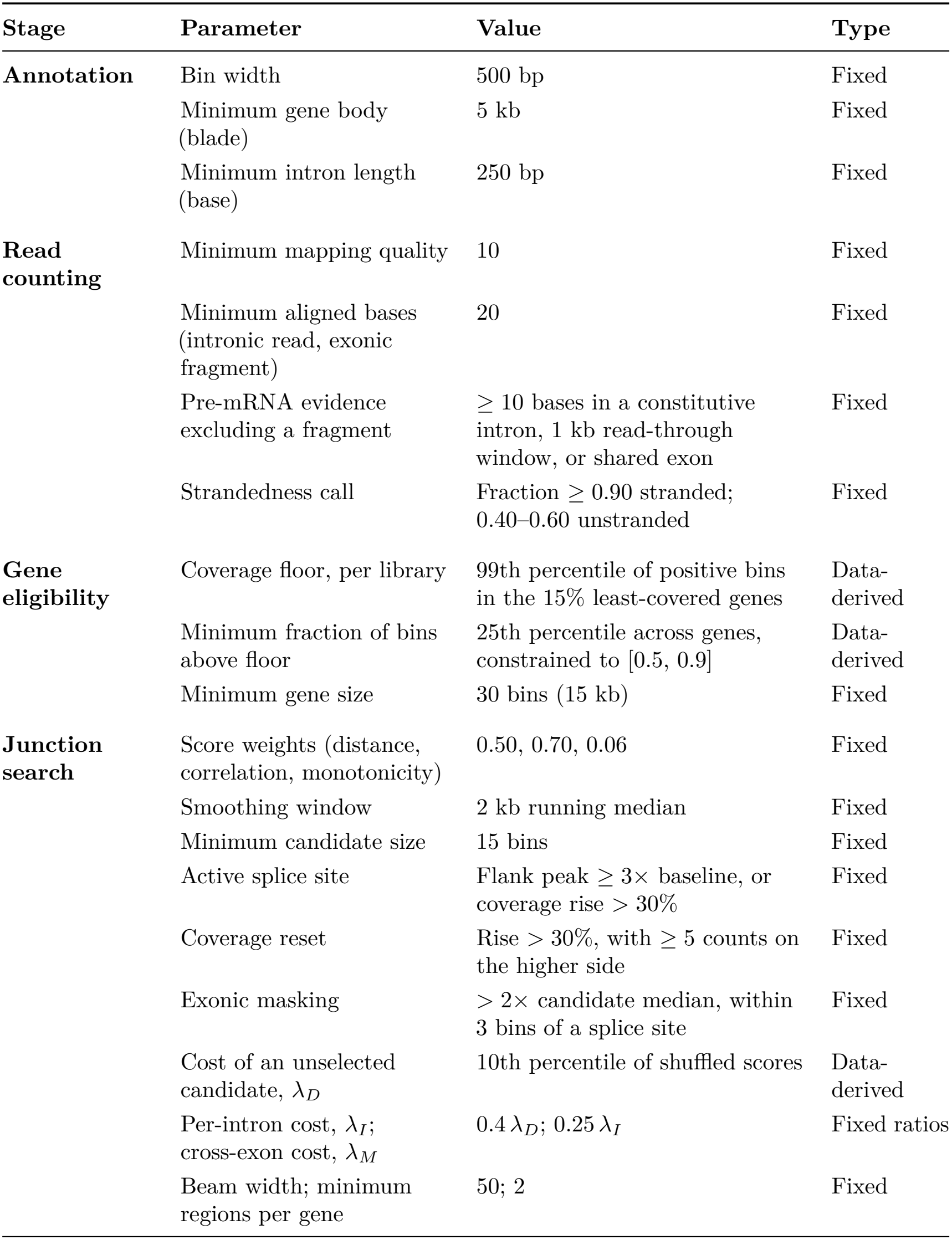
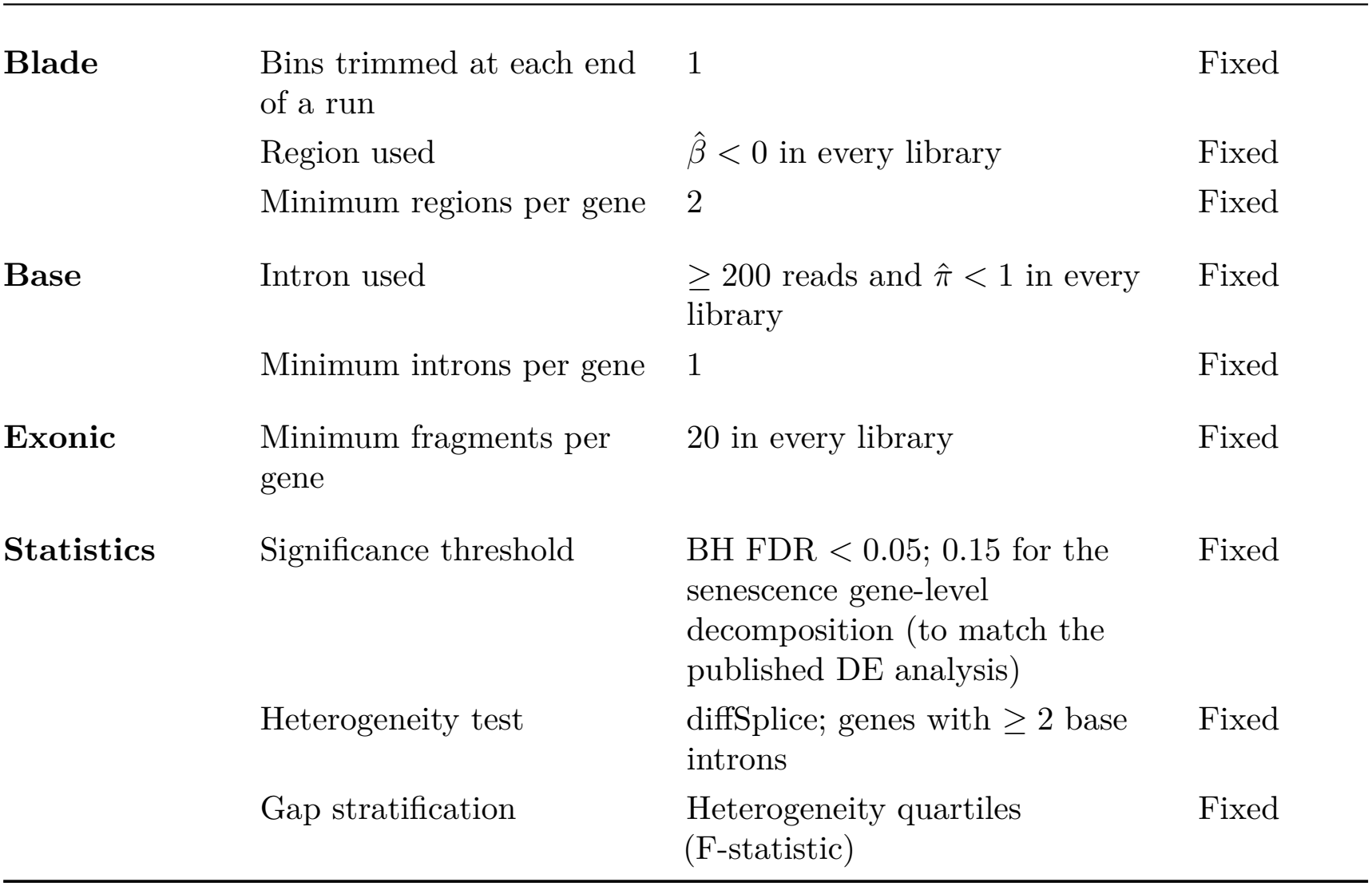
Main TreqRate parameters. Fixed values are identical across datasets; data-derived values are recalculated independently for each dataset using its own coverage.

| **Stage** | **Parameter** | **Value** | **Type** |
|---|---|---|---|
| **Annotation** | Bin width | 500 bp | Fixed |
|  | Minimum gene body (blade) | 5 kb | Fixed |
|  | Minimum intron length (base) | 250 bp | Fixed |
| **Read counting** | Minimum mapping quality | 10 | Fixed |
|  | Minimum aligned bases (intronic read, exonic fragment) | 20 | Fixed |
|  | Pre-mRNA evidence excluding a fragment | ≥ 10 bases in a constitutive intron, 1 kb read-through window, or shared exon | Fixed |
|  | Strandedness call | Fraction ≥ 0.90 stranded; 0.40–0.60 unstranded | Fixed |
| **Gene eligibility** | Coverage floor, per library | 99th percentile of positive bins in the 15% least-covered genes | Data-derived |
|  | Minimum fraction of bins above floor | 25th percentile across genes, constrained to [0.5, 0.9] | Data-derived |
|  | Minimum gene size | 30 bins (15 kb) | Fixed |
| **Junction search** | Score weights (distance, correlation, monotonicity) | 0.50, 0.70, 0.06 | Fixed |
|  | Smoothing window | 2 kb running median | Fixed |
|  | Minimum candidate size | 15 bins | Fixed |
|  | Active splice site | Flank peak ≥ 3× baseline, or coverage rise > 30% | Fixed |
|  | Coverage reset | Rise > 30%, with ≥ 5 counts on the higher side | Fixed |
|  | Exonic masking | > 2× candidate median, within 3 bins of a splice site | Fixed |
|  | Cost of an unselected candidate, *λ<sub>D</sub>* | 10th percentile of shuffled scores | Data-derived |
|  | Per-intron cost, *λ<sub>I</sub>*; cross-exon cost, *λ<sub>M</sub>* | 0.4 *λ<sub>D</sub>*; 0.25 *λ<sub>I</sub>* | Fixed ratios |
|  | Beam width; minimum regions per gene | 50; 2 | Fixed |
| **Blade** | Bins trimmed at each end of a run | 1 | Fixed |
|  | Region used | *β̂* < 0 in every library | Fixed |
|  | Minimum regions per gene | 2 | Fixed |
| **Base** | Intron used | ≥ 200 reads and *π̂* < 1 in every library | Fixed |
|  | Minimum introns per gene | 1 | Fixed |
| **Exonic** | Minimum fragments per gene | 20 in every library | Fixed |
| **Statistics** | Significance threshold | BH FDR < 0.05; 0.15 for the senescence gene-level decomposition (to match the published DE analysis) | Fixed |
|  | Heterogeneity test | diffSplice; genes with ≥ 2 base introns | Fixed |
|  | Gap stratification | Heterogeneity quartiles (F-statistic) | Fixed |

**Supplementary Table S3:** Statistical procedures. Unit, the independent replicate of each test. All tests two-sided. BH, Benjamini–Hochberg false discovery rate.

| Analysis | Unit | Procedure | Multiplicity; threshold |
|---|---|---|---|
| Per-gene change (initiation A/B, elongation A/B, anchor gap) | Library | limma, ~condition, unweighted; eBayes(robust = TRUE, trend = TRUE), variance prior trending on the quantity’s abundance; no pairing or batch term | BH per quantity; FDR < 0.05 |
| Gene-level decomposition (processing, half-life, initiation, elongation calls) | Library | Gene’s gap minus the model-wide gap, tested with the SE and df of the gap test (conservative); routes by the significant components and the share carried by base or exon (≥ 2/3) | BH within the gene set (≥ 2 gated introns); FDR < 0.05, 0.15 for senescence (to match the published DE analysis) |
| Per-gene intron heterogeneity | Library | limma-voom diffSplice (robust) on intronic base levels per intron (TMM normalisation, edgeR), introns in place of exons; gene-level *F* test | BH; FDR < 0.05 |
| Global elongation shift | Library | Library medians of the elongation change; pooled-variance *t*-test, 95% CI | None (one test per anchor) |
| Heterogeneity decomposition (Q4−Q1) | Held-out library pair | Heterogeneity from the remaining libraries; gap, base and exon change from the held-out pair; median and range over pairs | Descriptive; no *P* |
| Replicate nulls | Library pair | The same quantity from within-condition library pairs, at the same averaging level as treatment–control pairs | Reference only |
| Gene-group contrasts (Supplementary Fig. S3a,b; Fig. 6f) | Gene | Bootstrap CI of the difference in medians, resampling genes within groups | None |
| Blade/base ratio (Fig. 5e; Supplementary Fig. S5c) | Gene–model | Ratio of median sign-aligned changes; 95% percentile bootstrap over genes, 2000 resamples | None |
| MYC-dependence score (Fig. 4, Supplementary Fig. S4) | Library | Per library, partial Spearman *ρ* of exonic deviation with MYC dependence given mean level; Welch *t*-test on library scores, 4 vs 4 | None (pre-specified contrasts) |
| METTL3 m<sup>6</sup>A-class and dose tests (Fig. 6) | Library, within line | Per-library scores (M3−M0 class difference; dose gradient, 4+ minus 1 m6A site); exact permutation of treatment labels within each line (20 assignments; smallest *P* = 0.10), panel statistic = mean over lines, over all 20<sup>6</sup> joint assignments (smallest *P* = 3.1 × 10<sup>−8</sup>) | None (pre-specified) |

**Supplementary Table S4:** Sequencing depth, alignment, intronic signal and TreqRate eligibility per comparison. Lib., control / treatment libraries. Input reads (millions, after trimming) and uniquely mapped reads (%) from STAR. Intronic counts (millions) and intronic % of gene-body counts: TreqRate 500-bp gene-body bins (strand-specific, split-read counting), intronic bins overlapping no annotated exon of any gene on either strand; counts are alignment–bin overlaps, not reads. Median over the libraries of the comparison; intronic %, median [minimum–maximum]. Per-library values in Supplementary Data 1. Genes tested: genes with a test result for initiation and elongation under Anchor A (processing unchanged) and Anchor B (stability unchanged) and for the anchor gap; Het., genes with an intron-level estimate (at least two gated introns). The WT libraries are shared by the three MYC comparisons. Dox, doxorubicin; OIS, oncogene (HRAS)-induced; RS, replicative; IR, irradiation; STM, STM3675.

|  |  |  |  |  |  | Genes tested |  |  |  |  |  |
|  |  | Input | Unique | Intronic | Intronic | Initiation |  | Elongation |  |  |  |
| Comparison | Lib. | reads (M) | (%) | counts (M) | (%) | A | B | A | B | Gap | Het. |
|---|---|---|---|---|---|---|---|---|---|---|---|
| *Figs. 2,3; Supplementary Figs. S1– S3* |  |  |  |  |  |  |  |  |  |  |  |
| R749H vs WT | 3/3 | 99.2 | 88.8 | 62.0 | 40.7 [38.7–41.6] | 9707 | 12499 | 2236 | 2245 | 9167 | 6800 |
| Pla-B vs DMSO | 2/2 | 24.2 | 92.7 | 10.5 | 31.2 [28.5–36.2] | 4261 | 9543 | 913 | 979 | 3977 | 2038 |
| SMG1i vs DMSO | 3/3 | 227.5 | 83.5 | 132.2 | 33.4 [32.0–35.7] | 11628 | 13009 | 3250 | 3258 | 11086 | 9640 |
| *MYC, Fig. 4, Supplementary Fig. S4* |  |  |  |  |  |  |  |  |  |  |  |
| WT vs EV | 4/4 | 75.9 | 87.2 | 13.7 | 10.7 [9.5–13.2] | 4967 | 10853 | 967 | 1144 | 4684 | 2144 |
| ΔMB0 vs WT | 4/4 | 75.9 | 88.0 | 13.7 | 11.1 [9.5–13.2] | 5857 | 11025 | 1213 | 1352 | 5543 | 2929 |
| ΔMBII vs WT | 4/4 | 75.9 | 85.8 | 13.7 | 11.3 [9.5–13.2] | 4965 | 10965 | 842 | 1004 | 4687 | 2130 |
| *Senescence, Fig. 5, Supplementary Fig. S5* |  |  |  |  |  |  |  |  |  |  |  |
| WI-38 Dox | 2/2 | 87.0 | 79.9 | 18.8 | 13.8 [13.6–15.8] | 4587 | 10244 | 958 | 1017 | 4386 | 2313 |
| WI-38 OIS | 2/2 | 93.6 | 73.0 | 19.1 | 17.0 [10.8–25.2] | 4370 | 9914 | 746 | 805 | 4178 | 1998 |
| IMR-90 RS | 2/2 | 106.3 | 72.5 | 25.8 | 17.8 [16.0–21.1] | 5452 | 10288 | 1380 | 1439 | 5229 | 3031 |
| HUVEC IR | 3/3 | 101.6 | 85.1 | 30.7 | 19.3 [18.3–20.5] | 6555 | 10201 | 1759 | 1810 | 6287 | 4116 |
| *METTL3 inhibition (STM vs DMSO), Fig. 6* |  |  |  |  |  |  |  |  |  |  |  |
| CAOV3 | 3/3 | 115.7 | 85.8 | 20.0 | 23.7 [19.5–29.7] | 7265 | 12658 | 1599 | 1624 | 6955 | 4448 |
| A549 | 3/3 | 104.2 | 83.6 | 20.9 | 26.1 [23.6–28.1] | 6591 | 11913 | 2096 | 2183 | 6281 | 3933 |
| COV644 | 3/3 | 100.5 | 83.9 | 20.8 | 28.8 [26.7–32.7] | 6528 | 11999 | 1910 | 1995 | 6230 | 3898 |
| EFO21 | 3/3 | 98.5 | 84.1 | 17.9 | 26.3 [25.7–31.4] | 6217 | 12553 | 1749 | 1836 | 5920 | 3464 |
| OE21 | 3/3 | 97.9 | 81.1 | 14.4 | 20.1 [18.9–23.0] | 6167 | 11948 | 1600 | 1701 | 5889 | 3318 |
| SKOV3 | 3/3 | 93.2 | 84.3 | 18.4 | 24.2 [22.5–29.6] | 6419 | 12105 | 2094 | 2215 | 6147 | 3812 |

**Supplementary Table S5:**
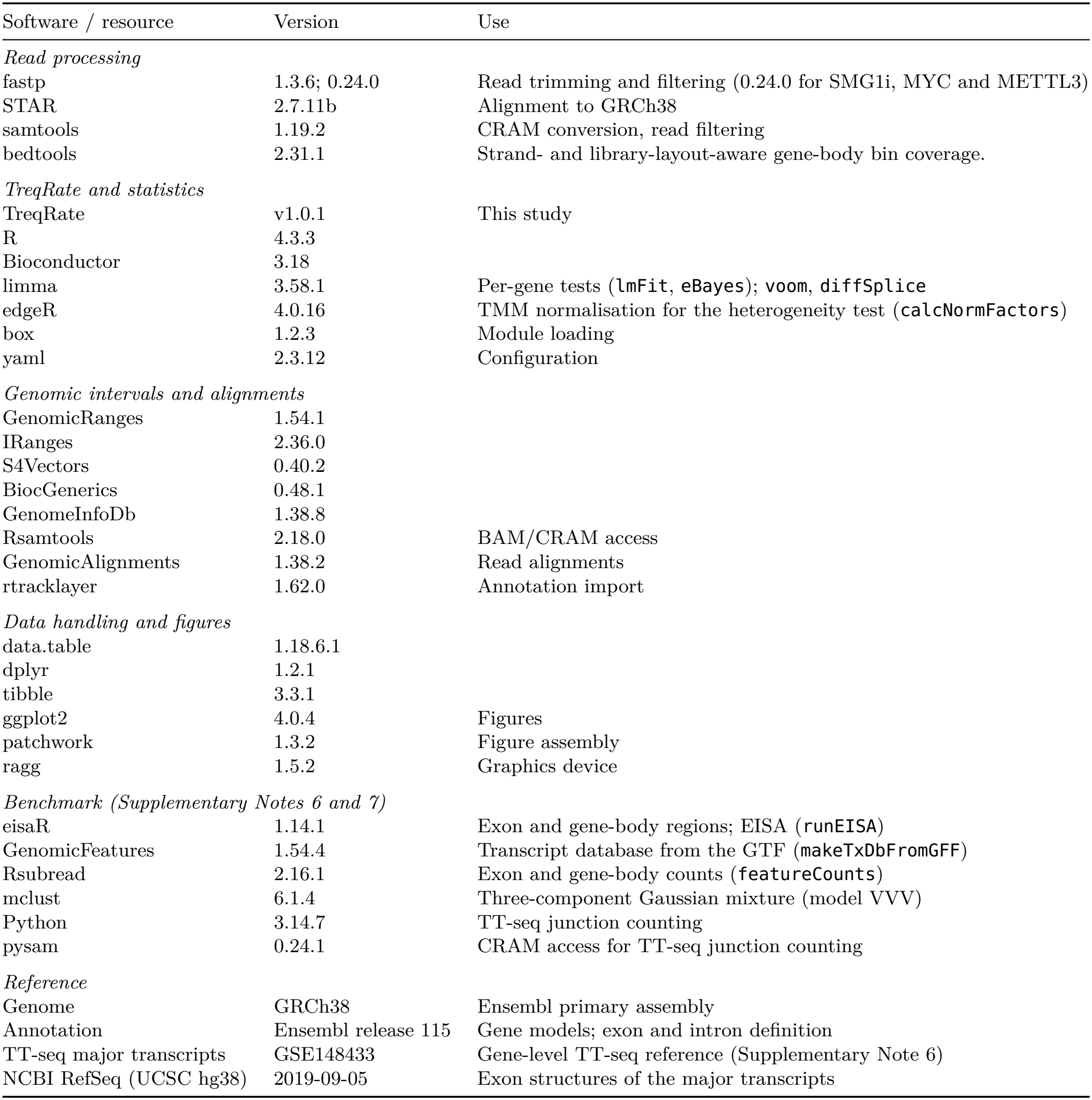
Software and reference data.

| Software / resource | Version | Use |
|---|---|---|
| *Read processing* |  |  |
| fastp | 1.3.6; 0.24.0 | Read trimming and filtering (0.24.0 for SMG1i, MYC and METTL3) |
| STAR | 2.7.11b | Alignment to GRCh38 |
| samtools | 1.19.2 | CRAM conversion, read filtering |
| bedtools | 2.31.1 | Strand- and library-layout-aware gene-body bin coverage. |
| *TreqRate and statistics* |  |  |
| TreqRate | v1.0.1 | This study |
| R | 4.3.3 |  |
| Bioconductor | 3.18 |  |
| limma | 3.58.1 | Per-gene tests (lmFit, eBayes); voom, diffSplice |
| edgeR | 4.0.16 | TMM normalisation for the heterogeneity test (calcNormFactors) |
| box | 1.2.3 | Module loading |
| yaml | 2.3.12 | Configuration |
| *Genomic intervals and alignments* |  |  |
| GenomicRanges | 1.54.1 |  |
| IRanges | 2.36.0 |  |
| S4Vectors | 0.40.2 |  |
| BiocGenerics | 0.48.1 |  |
| GenomeInfoDb | 1.38.8 |  |
| Rsamtools | 2.18.0 | BAM/CRAM access |
| GenomicAlignments | 1.38.2 | Read alignments |
| rtracklayer | 1.62.0 | Annotation import |
| *Data handling and figures* |  |  |
| data.table | 1.18.6.1 |  |
| dplyr | 1.2.1 |  |
| tibble | 3.3.1 |  |
| ggplot2 | 4.0.4 | Figures |
| patchwork | 1.3.2 | Figure assembly |
| ragg | 1.5.2 | Graphics device |
| *Benchmark (Supplementary Notes 6 and 7)* |  |  |
| eisaR | 1.14.1 | Exon and gene-body regions; EISA (runEISA) |
| GenomicFeatures | 1.54.4 | Transcript database from the GTF (makeTxDbFromGFF) |
| Rsubread | 2.16.1 | Exon and gene-body counts (featureCounts) |
| mclust | 6.1.4 | Three-component Gaussian mixture (model VVV) |
| Python | 3.14.7 | TT-seq junction counting |
| pysam | 0.24.1 | CRAM access for TT-seq junction counting |
| *Reference* |  |  |
| Genome | GRCh38 | Ensembl primary assembly |
| Annotation | Ensembl release 115 | Gene models; exon and intron definition |
| TT-seq major transcripts | GSE148433 | Gene-level TT-seq reference (Supplementary Note 6) |
| NCBI RefSeq (UCSC hg38) | 2019-09-05 | Exon structures of the major transcripts |

**Supplementary Table S6:** Alignments counted per library type.

| **Library** | **Layout** | **Alignments counted** |
|---|---|---|
| Reverse | Paired-end | Read 1 on the opposite strand and read 2 on the same strand |
| Forward | Paired-end | Read 1 on the same strand and read 2 on the opposite strand |
| Reverse | Single-end | Reads on the opposite strand |
| Forward | Single-end | Reads on the same strand |
| Unstranded | Either | All reads |

## Supplementary Note 1: Annotation

### Gene bodies

Protein-coding genes on the primary chromosomes (1–22, X, Y, MT) with a gene body length of at least 5 kb are tiled into consecutive 500 bp bins from their lowest genomic coordinate, so that the shorter remainder bin lies at the 3^′^ end of plus-strand genes and at the 5^′^ end of minus-strand genes. Bins overlapping any other annotated gene, of any biotype and on either strand are removed, and genes with fewer than five remaining bins are discarded. Gene names shared by more than one gene identifier (e.g. pseudoautosomal copies) are removed. For each gene, the donor and acceptor coordinates of all its annotated transcripts are recorded as candidate junction sites for intron selection (Supplementary Note 3). The introns used for blade estimation are therefore not taken from a representative transcript, but are selected from the data (Supplementary Note 3).

### Representative transcript and introns

One transcript per protein-coding gene is selected among its protein-coding transcripts by the hierarchy MANE Select, Ensembl canonical, APPRIS principal isoform, transcript support level and, finally, the most downstream transcription start site. Transcript tags are read directly from the GTF text. Introns are defined as the gaps between consecutive exons of the selected transcript, numbered in transcription order, and retained if at least 250 bp long. This intron set is used for the base (Supplementary Note 5) and for intron heterogeneity (Section 4.9). For unstranded libraries, introns overlapping a gene on the opposite strand are removed to limit antisense signal.

### Exonic count intervals

The exonic count uses three interval sets derived from each gene’s representative transcript: its exons, in which fragments are counted, its constitutive introns, defined as its introns minus every base that is exonic on any annotated transcript on the same strand, and a read-through window of 1 kb downstream of the gene 3^′^ end, minus any other annotated gene on either strand. Fragments reaching into a constitutive intron or the read-through window are treated as pre-mRNA-derived and excluded (Methods). Fragments reaching into a shared exonic stretch cannot be assigned to one gene and are excluded as well; stretches shared with a gene on the same strand are used in every library, and stretches shared with a gene on the opposite strand only in unstranded libraries.

## Supplementary Note 2: Library layout, strandedness and coverage

### Library layout definition

The read layout is taken from the alignment flags, with a library treated as paired-end if its primary mapped alignments carry the SAM paired flag (0x1) and as single-end otherwise. Libraries in which more than 5% of primary mapped alignments disagreed with the majority layout were rejected, since a single counting rule cannot describe them.

### Strandedness inference

A random subset of approximately 400000 primary alignments with MAPQ ≥ 30 (fixed seed; read 1 only for paired-end libraries) was sampled from each library, split into its aligned blocks and intersected with the gene-body bins (Supplementary Note 1). Each read was compared with the strand of the gene it overlapped, and reads overlapping genes on both strands were set aside. The forward fraction *p*_fwd_, the fraction of the remaining reads oriented like their gene, classified the library as forward (*p*_fwd_ ≥ 0.9), reverse (*p*_fwd_
≤ 0.1) or unstranded (0.4 ≤ *p*_fwd_ ≤ 0.6). Intermediate values, or fewer than 1000 informative reads, stop the analysis, because the strandedness is then unresolved.

### Gene body bin coverage

Primary alignments with MAPQ ≥ 10, not flagged as duplicate, secondary, supplementary, or QC-failed are counted in each bin with BEDTools coverage -split -counts, where an alignment counts once in every bin overlapped by one of its aligned blocks, so introns spliced out of a read receive no counts. Which alignments are counted depends on library type (Supplementary Table S6)

### Intronic read positions

For the intronic base, alignments passing the same filters are split into their aligned blocks (CIGAR M, =, X), and in stranded libraries, assigned to the strand of the transcript they derive from (Supplementary Table S6). Only alignments from the strand of the intron’s gene are used. An alignment contributes to an intron if at least 20 of its aligned bases fall inside it, and then contributes exactly one position: the midpoint of its aligned bases inside the intron, weighted by block length and clipped to the intron, expressed as the relative position *r* ∈ [0, 1] in the direction of transcription.

### Exonic fragments

For the exonic count, the unit is the fragment, including both mates of a paired-end fragment, grouped by read name, or a single-end read. Fragments whose mate records cannot be paired unambiguously are discarded. A fragment is assigned to a gene if its exonic bases overlap the exons of exactly one gene’s representative transcript, and is counted if it has at least 20 such bases and fewer than 10 bases in the gene’s constitutive introns, read-through window or applicable shared exonic stretches (Supplementary Note 1), with aligned bases summed over both mates.

## Supplementary Note 3: Intron selection for blade estimation

### Gene eligibility

Before intron selection, genes are retained only if their coverage is sufficient in every library. For each library, a coverage floor is set to the 99th percentile of positive bin counts, among that library’s least covered 15% of genes (genes with at least 20 bins). The reference set is widened in steps up to 30% if it holds fewer than 50 positive bins, so that the floor scales with sequencing depth. For every gene, the fraction of its bins that passes the floor is computed in each library, and genes are only retained if the smallest of these fractions reaches a threshold set to the 25th percentile of its distribution across genes, bounded between 0.5 and 0.9. Genes with any library entirely without coverage, or with fewer than 30 bins (15 kb) after the exclusions noted in Supplementary Note 1 are discarded.

### Active splice site definition

For each gene, the annotated donor and acceptor positions of all annotated transcripts are considered. A position is retained as active if, in at least one library, the highest bin within three bins of it is at least three times the median coverage of the intronic baseline 6-12 bins away, or if coverage rises across it in the direction of transcription by more than 30% relative to the larger of the two flanking medians. Positions that cannot be judged (too few baseline bins) and the first and last annotated positions are always retained.

### Candidate regions

Each active junction position is paired with up to five following active positions, and all annotated introns between the active positions are added, to define the candidate introns. Candidates shorter than 15 bins are discarded, as are candidates containing a coverage reset, since such a span exhibits a profile of two introns (two sawtooth “teeth”). Within each candidate, bins within three bins of an internal splice site, whose coverage exceeds twice the candidate median of that library are masked as exonic signal. A candidate is scored only if every library retains at least 15 unmasked bins and at least one library reaches a 90th-percentile coverage above an expression floor.

### Shape score

In each library, coverage is smoothed by a running median of 2 kb, and compared with a straight line falling, in the direction of transcription, from the 90th to the 10th percentile of the candidate’s coverage. Three penalties in range [0, 1] are combined as a weighted mean for each candidate: the median absolute difference between smoothed coverage and the line after rescaling them to a common range (weight 0.5), one minus their correlation (0.7) and the fraction of steps rising in the direction of transcription (0.06). The candidate score *s_r_* is the mean over libraries.

### Penalty calibration

Each candidate is also scored after block-wise shuffling of its bins (in blocks of five bins), which preserves local correlation between bin coverage, but destroys the slope signal. The cost of leaving a candidate unselected, *λ_D_*, is set to the 10th percentile of all shuffled scores in the dataset, so that a candidate enters a selection only if it fits better than the best tenth of noise. The per-intron cost is *λ_I_* = 0.4 *λ_D_* and the additional cost for candidates that are not annotated introns (and therefore span potential exons) is *λ_M_* = 0.25 *λ_I_*.

### Beam search and merging

Candidates are visited in genomic order, and partial selections of non-overlapping candidates are extended with Eq. 8, keeping the 50 cheapest at each step. The cheapest selection with at least two regions is retained. Neighboring selected regions are then merged when coverage does not rise across their boundary, comparing the medians of the last three and first three bins, pooled over libraries, in the direction of transcription. A merged region keeps the bins of both parts, but not those of the exon between them. Merging can leave a gene with a single region; such genes are lost at aggregation (Supplementary Note 4).

## Supplementary Note 4: Edge trimming and OLS blade estimation

### Relative positions and handling of gaps between bins

The bins of each selected region (Supplementary Note 3) are ordered by genomic coordinates, and each bin *b* with midpoint *m_b_* is assigned *r_b_*= (*m_b_* − *ℓ*)*/*(*h* − *ℓ* + 1) on the plus strand and *r_b_* = (*h* − *m_b_*)*/*(*h* − *ℓ* + 1) on the minus strand, where *ℓ* and *h* are the first and last coordinates of the region’s bins, so that *r* increases in the direction of transcription. This allows reordering bins based on positions computed from genomic coordinates rather than the initial ranking, so bins absent from a region (removed for overlapping another gene (Supplementary Note 1) or lying in the exon between two parts of a merged region) leave a gap that reflects their true length for slope fitting.

### Edge trimming

The bins of a region form one or more sets of consecutive bins, that are separated by bin gaps. The first and last bin of every such set are excluded from the fit, because a terminal bin can contain up to half a bin of the flanking exon, even after masking, since bins are tiled independently of splice sites. Bins masked as exonic signal (Supplementary Note 3) are excluded only in the library in which they were masked and do not split a run, so the bins entering a fit can differ slightly between libraries. Trimming is applied after *r* is assigned and does not rescale positions.

### Fit

For region *r* of gene *g* in library *s*, the raw counts of the remaining bins are fitted by unweighted ordinary least squares (Eq. 9), without any normalization. Under Eq. 1 the expected count of a bin at position *r* is proportional to 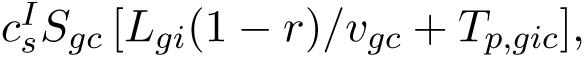 where *L_gi_* is the length of the region, so 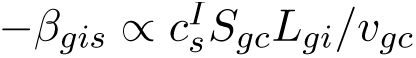 while the intronic base enters only the intercept. Bin width is common to all genes of a library and is absorbed into *c_s_^I^*, and *L_gi_* is identical in all libraries, so both cancel in Eq. 11.

### Gene-level aggregation

An intron enters the gene level only if *β̂_gis_* < 0 in every library, so that all libraries of a dataset share the same intron set per gene. Genes that after the merge (Supplementary Note 3) have fewer than two such regions are dropped. The per-gene blade level *l_gs_^blade^* (Eq. 10) is the unweighted mean of log_2_(−*β̂_gis_*), over this selected intron set. On a fixed set, the difference of two library levels equals the mean of the intron-level differences. Individual library levels retain *c_s_^I^* which cancels against the base level of the same library in the elongation contrasts.

## Supplementary Note 5: Intronic base estimation

### Read positions and counts

For intron *i* of gene *g* in library *s*, the intronic observations are defined as the alignments with at least 20 aligned bases inside the intron interval (Supplementary Note 2), each contributing one relative position *r_k_* ∈ [0, 1]. The read count *n_gis_* is the number of these alignments. Mates of a paired-end fragment are counted separately.

### Mixture model

Under Eq. 1, the density of read positions along the intronic interval is proportional to *T_t,gic_*(1 − *r*) + *T_p,gic_*. Normalized on [0, 1] this is the mixture of Eq. 12, a uniform base and a triangular blade 2(1−*r*), with blade fraction 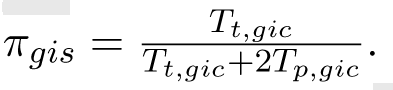 The base is then 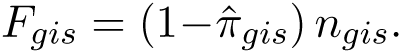 The model assumes that intronic RNA is removed after the 3^′^ splice site has been transcribed.

### Fit

With *u_k_* = 1 − 2*r_k_*, the log-likelihood 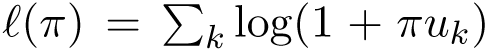 is concave on [0, 1], so its maximum is unique: 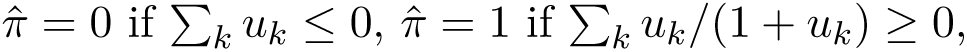 and otherwise it is found by one-dimensional optimization.

### Gene-level aggregation

An intron is used only if it has at least 200 reads and *π̂* *<* 1 in every library, so all libraries share one intron set per gene. The gene level (Eq. 13) is the unweighted mean of log_2_ *F_gis_* over this set; its change therefore contains the mean change of log_2_ *T_p,gi_* over the gene’s introns, which is the quantity Anchor A assumes to be unchanged.

## Supplementary Note 6: TT-seq reference for splicing completion

### Data

TT-seq data of K562 cells treated for 1 h with pladienolide B or DMSO, two replicates per condition, from the same study as the total RNA-seq libraries [25] (GSE148433). Reads were trimmed with fastp, and aligned with STAR to the same GRCh38 index as the total RNA-seq (Methods).

### Splicing completion

For each intron and library, read pairs from primary alignments with mapping quality ≥ 10 were counted once each, and only on the strand of the intron. A pair was counted as spliced (*J*) if an alignment gap matched the intron exactly, with at least 8 aligned bases on each side, and as unspliced at the acceptor (*U*_3_) if one continuous aligned block crossed the 3^′^ splice site with at least 8 bases on each side. Pairs with both spliced and unspliced evidence for the same intron were discarded. Splicing completion was defined as *R*_3_ = *J/*(*J* + *U*_3_), for introns with *J* + *U*_3_ ≥ 10 in every library, and splicing impairment was the mean completion of the DMSO libraries minus that of the Pla-B libraries, so that positive values indicate less complete splicing under Pla-B.

### Gene-level reference (**Fig 3e**)

To keep the TT-seq reference independent of annotation and intron selection, it was built on the major transcripts defined by Caizzi et al. [25], with exon structures taken from the UCSC hg38 NCBI RefSeq annotation. A major transcript was matched to RefSeq by accession on the same chromosome and strand, with at least 50% overlap, and excluded if it had a single exon or overlapping exons, or if its first exon was at most 100 bp long. Impairment was averaged over the eligible introns of each gene, and genes with at least two eligible introns were kept.

### Intron-level comparison (Supplementary Fig S2e,f)

Junctions were also counted at the introns that TreqRate used for the intronic base in the Pla-B analysis, keeping introns whose coordinates matched the intron of the representative Ensembl 115 transcript exactly. The impairment of each intron was compared with its change in intronic base, the fitted log_2_ fold change of the intron-level model, by Spearman correlation. For the within-gene comparison, both measurements were centered on their gene means, in genes with at least two matched introns. Confidence intervals came from a bootstrap that resampled whole genes (2000 resamples), so that the dependence between introns of a gene is kept.

## Supplementary Note 7: Benchmark against exon-intron split analysis

### Counting

Exonic and gene-body regions were built from the Ensembl 115 annotation that was used also in the TreqRate analyses with eisaR (getRegionsFromTxDb, exons extended by 10 bp, stranded). Read pairs were counted with Rsubread featureCounts [55] on the BAM files used by TreqRate, with mapping quality ≥ 10 and primary alignments only, and with the strandedness of each dataset, as defined by TreqRate (R749H and SMG1i reverse, Pla-B forward). Intronic counts were gene-body minus exonic counts, and the few negative values, where the 10 bp exon extension exceeds the gene body, were set to zero.

### EISA analysis

runEISA was run per dataset with method Gaidatzis2015, which reproduces the original procedure [5]: exonic and intronic counts are normalized separately to their library totals, genes are filtered on expression, changes are computed on log_2_ counts and tested with edgeR’s likelihood-ratio test.

### Global shifts

For EISA, the intronic and exonic counts were normalized to their library total over all genes, and the median over EISA’s genes was taken per library for the intronic level, the exonic level, and their difference. The difference between the condition means of these library medians was tested using a two-sided pooled *t*-test, as for TreqRate’s global elongation and anchor gap.

### Per-gene comparisons

Under Pla-B, the TreqRate anchor gap and EISA’s intron-minus-exon change were each correlated with the loss of splicing completion measured by TT-seq (Supplementary Note 6). Under SMG1i, minus the anchor gap and EISA’s exon-minus-intron change were correlated with the change in log_2_ mean mRNA lifetime estimated by EZbakR from the same libraries [29]. Both methods were evaluated on the same genes, those with every compared estimate and the measurement, and the difference between the two methods’ Spearman correlation was given a 95% percentile interval from a paired bootstrap over genes (2000 resamples). For the figure, genes were binned into deciles of the measurement, and each method’s estimate was expressed as its mean rank percentile per decile (rank − 0.5)*/n*, which averages 0.5 when the estimate is unrelated to the measurement.

### Assignment of genes to their perturbation

For each dataset and gene, the changes in the observables (intronic base, blade and exonic density) were averaged over all cross-condition library pairs, and TreqRate’s features were the two elongation estimates, base minus blade (Anchor A) and exon minus blade (Anchor B). EISA’s features were its intronic and exonic changes. Only genes with every feature in all three datasets, in both the cross- and within-condition pairs were kept. Each feature set was standardized and fitted with a three-component Gaussian mixture with full covariance (mclust, model VVV) [56]. Agreement was defined as the fraction of genes in the best one-to-one assignment of cluster to perturbations, and separation was measured by the adjusted Rand index (ARI). Confidence intervals for each ARI and for the difference of the two methods came from a paired bootstrap over genes (2000 resamples). As a within-condition reference, the same procedure was applied to one pair of control libraries per experiment (WT1 vs WT2, DMSO_1 vs DMSO_2, DMSO1 vs DMSO2).

## Supplementary Note 8: External measure of MYC dependence

Genes were stratified in the MYC analyses using an external measure of transcriptional dependence on MYC, derived from Muhar et al. [39]. In that study MYC was fused to an auxin-inducible degron, and newly synthesized RNA was quantified by SLAM-seq after treatment with 100 *µ*M indole-3-acetic acid or vehicle for 90 minutes, with 4-thiouridine present for the final 60 minutes. We used twelve samples in total: three treated and three vehicle replicates in K562 and the same design in HCT116.

We used the authors’ per-sample SLAMdunk tcount outputs, which report total and T→C converted read counts over 3^′^ UTR intervals. Newly synthesized RNA abundance was computed from the converted read count as follows: for each sample, the converted-read count was divided by the sample’s summed total read count and multiplied by 10^6^, and intervals sharing an identifier

within a sample were summed. Genes were retained if their mean converted read count across the three vehicle replicates of a cell line was at least 10. MYC dependence was then defined as:

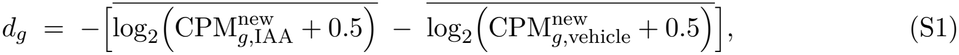

so that positive values denote genes whose synthesis falls when MYC is removed. Association with TreqRate estimates was measured as a partial Spearman correlation.

## Supplementary Note 9: Blade test of processing calls

A change in the intronic base without a change in exonic level can reflect a processing change, or opposing changes in initiation and mature mRNA half-life that cancel at the exon. The blade separates the two, since an initiation change moves the blade together with the base, whereas a processing change moves only the base. For processing calls on genes without differential expression change in the top two intronic coverage quintiles, the blade changed by 0.61 times the base change (ratio of medians; 95% bootstrap interval 0.31 to 0.81), whereas between replicate libraries both remained near zero. In genes with an initiation call, where blade and base are expected to move together, the same ratio was 0.92 (0.86 to 1.02). The processing calls therefore lie between processing alone and an input change, consistent with a mixture of processing changes and initiation changes offset at the exon by changes in half-life. The separation was resolved in an individual model only after doxorubicin, and individual cancelling genes could not be identified at this depth.

## Notes

https://zenodo.org/records/25384786

https://github.com/ioulioskon/TreqRate

### Competing Interest Statement

The authors have declared no competing interest.

### Summary of Updates

A benchmark against EISA (Gaidatzis et al, Nature Biotechnology 2012) was incorporated in the Results Section. Main text was reduced ~5000 (excluding Methods and Supplementary Data)

